# Engineering the AMA1–RON2 interface reveals functional plasticity and demonstrates vaccine-mediated protection against lethal blood-stage malaria

**DOI:** 10.64898/2026.12.15.774131

**Authors:** Deepti Sarkar, Sahana Kuchibhotla, Séverine Chevalley-Maurel, Pranav Gopakumar, Xuanyu Wu, Opeoluwa Adewale-Fasoro, Chris J. Janse, Blandine Franke-Fayard, Prakash Srinivasan

**Affiliations:** Department of Molecular Microbiology and Immunology, Johns Hopkins School of Public health, Johns Hopkins University, Baltimore, MD USA; Johns Hopkins Malaria Research Institute, Johns Hopkins School of Public health, Johns Hopkins University, Baltimore, MD USA; Leiden University Center for Infectious Diseases, Leiden University Medical Center, Leiden, The Netherlands

## Abstract

The interaction between apical membrane antigen 1 (AMA1) and rhoptry neck protein 2 (RON2) is conserved during merozoite invasion of erythrocytes and sporozoite invasion of hepatocytes and involves binding of a region of RON2 (RON2L) to the hydrophobic groove of AMA1. However, the functional significance of species-specific interactions at this interface remains unclear. To investigate this and develop an *in vivo* model for evaluating vaccines targeting *Plasmodium falciparum* AMA1 (PfAMA1), we generated transgenic *P. berghei* parasites expressing PfAMA1 replacing endogenous AMA1, with either cognate (species-matched) PfRON2L or non-cognate (species-mismatched) PbRON2L within the native PbRON2 protein. Despite limited binding of PbRON2L peptide to recombinant PfAMA1, parasites with non-cognate AMA1–RON2L pairing completed the life cycle, albeit with reduced blood-stage growth. Parasite growth improved following mosquito passage and prolonged maintenance in mice, accompanied by increased expression of genes encoding inner membrane complex and motor machinery components. Although PfAMA1 co-immunoprecipitated with RON2 containing either RON2L sequence, greater recovery of PfAMA1 and reduced susceptibility to low-pH dissociation suggest that cognate pairing favors a more stable association with the RON complex. Structural modeling revealed a similar binding mode of PbRON2L to both AMA1 orthologs but identified differences in key residue interactions that may contribute to weaker binding to PfAMA1. Vaccination with the PfAMA1–PfRON2L complex accelerated clearance of parasites expressing PfAMA1 and PbRON2L and protected against lethal infection by parasites expressing PfAMA1 and PfRON2L. Our findings reveal functional plasticity of the AMA1–RON2L interface and establish a stringent *in vivo* model for evaluating PfAMA1-targeted vaccines.

**Importance:** Malaria parasites rely on coordinated protein interactions to invade host cells. Although the interaction between apical membrane antigen 1 (AMA1) and rhoptry neck protein 2 (RON2) is evolutionarily conserved, the functional importance of species-specific interactions remains poorly understood. Using genetically engineered rodent malaria parasite *P.berghei*, we demonstrate that AMA1 from human malaria parasite *P.falciparum* can function with RON2 from another species despite differences in their molecular interactions. Interestingly, parasites overcame the initial growth defect associated with this pairing, accompanied by increased expression of genes encoding components of the invasion machinery. Restoring the natural pairing (PfAMA1-PfRON2L) was associated with increased parasite virulence.

These findings reveal unexpected functional plasticity in a conserved molecular interface and have broader implications for understanding the adaptability of invasion mechanisms in other apicomplexan parasites, including *Toxoplasma gondii*. Importantly, the engineered parasites also provide a stringent animal model for evaluating vaccines against human blood-stage malaria.

## Introduction

Despite recent advances in malaria vaccine development, there remains a need for vaccines that confer durable protection against *Plasmodium falciparum* (Pf). Invasion of host cells is an attractive target for intervention because it depends on coordinated interactions between parasite and host-cell proteins(1). During erythrocyte invasion, merozoites establish an intimate moving junction that accompanies parasite entry(2, 3). Apical membrane antigen 1 (AMA1), a micronemal protein displayed on the merozoite surface, and rhoptry neck protein 2 (RON2), delivered as part of the RON complex, have been implicated in this process(4–7).

A short extracellular loop of RON2, termed RON2L, engages the hydrophobic groove of AMA1, forming a defined molecular interface that contributes to moving junction formation during parasite invasion(4, 5, 8) Structural and biochemical studies have defined the AMA1–RON2L interface, and antibodies that interfere with this interaction inhibit erythrocyte invasion(4, 8–10). Although the AMA1–RON2 interaction is conserved among apicomplexan parasites, it is unclear to what extent AMA1 and RON2L sequences from different species are functionally compatible(5, 8, 11). Sequence divergence in AMA1 and RON2L raises the possibility that productive invasion favors species-matched interactions, although cross-species compatibility is retained in certain *Plasmodium* species combinations(12–15).

Previous studies showed that AMA1 from the rodent infecting *P. chabaudi* and human infecting *P. vivax* could partially or substantially replace PfAMA1 and support erythrocyte invasion in *P. falciparum* parasites *in vitro*(11, 13). Recent studies have shown that AMA1 preferentially recognizes RON2L from the same species, but that disruption of this interaction, as observed *in vitro* assays, does not necessarily abolish invasion(11, 13–16). It is therefore unclear whether the species preference observed in peptide-binding studies reflects a requirement for species-matched AMA1–RON2L interactions in the parasite or whether species-matched pairing confers an advantage in complex stability, invasion efficiency or parasite growth *in vivo*. Whether parasites can adapt to species-mismatched AMA1–RON2L pairing to overcome a potential growth defect also remains unknown.

AMA1 is an extensively studied blood-stage vaccine candidate; however, allelic polymorphism and the resulting strain specificity of vaccine-induced protective responses have complicated the development of broadly protective AMA1-based vaccines(17–22). In addition to multiallelic vaccine formulations, we have explored the use of AMA1 in its ligand-bound conformation as a strategy to overcome this limitation. Immunization with AMA1 complexed with RON2L enhances the induction of invasion-inhibitory antibodies and provides protection in both rodent and nonhuman primate malaria models(9, 23). More recently, structure-guided vaccine designs that mimic the AMA1–RON2L complex have elicited enhanced cross-neutralizing antibody responses against heterologous *P. falciparum* strains(24, 25). Despite these advances, evaluating the protective efficacy of PfAMA1-targeted vaccines *in vivo* remains challenging because *P. falciparum* does not naturally establish blood-stage infections in conventional mice. Replacement of endogenous AMA1 in *P. berghei* with PfAMA1 could provide a small-animal model for evaluating the protective efficacy of PfAMA1-targeted vaccines. Furthermore, given the demonstrated role of AMA1 and RON proteins in sporozoite invasion of mosquito salivary glands and mammalian RBC and hepatocyte(26, 27), these parasites would also allow us to examine the functional compatibility of PfAMA1 with the endogenous invasion machinery at different stages of the parasite life cycle.

Here, we generated chimeric *P. berghei* parasites to determine whether PfAMA1 can replace endogenous PbAMA1 without replacement of PbRON2L and whether species-matched AMA1–RON2L pairing confers an advantage for parasite growth *in vivo*. Although parasites expressing PfAMA1 in the presence of PbRON2L initially grew slowly, growth improved following mosquito passage and prolonged maintenance in mice. We examined the biochemical and structural basis for the compatibility of PfAMA1 with PbRON2L and investigated potential transcriptional changes associated with recovery of parasite growth. We also evaluated the utility of parasites expressing PfAMA1 with either PbRON2L or PfRON2L for assessing the protective efficacy of PfAMA1-targeted vaccines *in vivo*.

## Results

### Generation of chimeric *P. berghei* parasites expressing *P. falciparum* AMA1 and RON2L

To develop an *in vivo* model for evaluating PfAMA1-targeted vaccines and to examine the importance of species-matched AMA1–RON2L interactions, we generated a series of transgenic *Plasmodium berghei* ANKA lines expressing *P. falciparum* AMA1 (PfAMA1) and, in selected lines, a chimeric RON2 containing the *P. falciparum* RON2L region (Fig. 1A). We first introduced the Pf*ama1* coding sequence, flanked by *P. berghei ama1* UTRs, into the silent *s1* locus of the *P.berghei* reference GIMO line 2149cl2(28). Following double-crossover integration and negative selection, the resulting line 3456 retained endogenous Pb*ama1* while expressing PfAMA1. Diagnostic PCR confirmed integration in independently derived clones (Fig. S1).

**Fig. 1.**
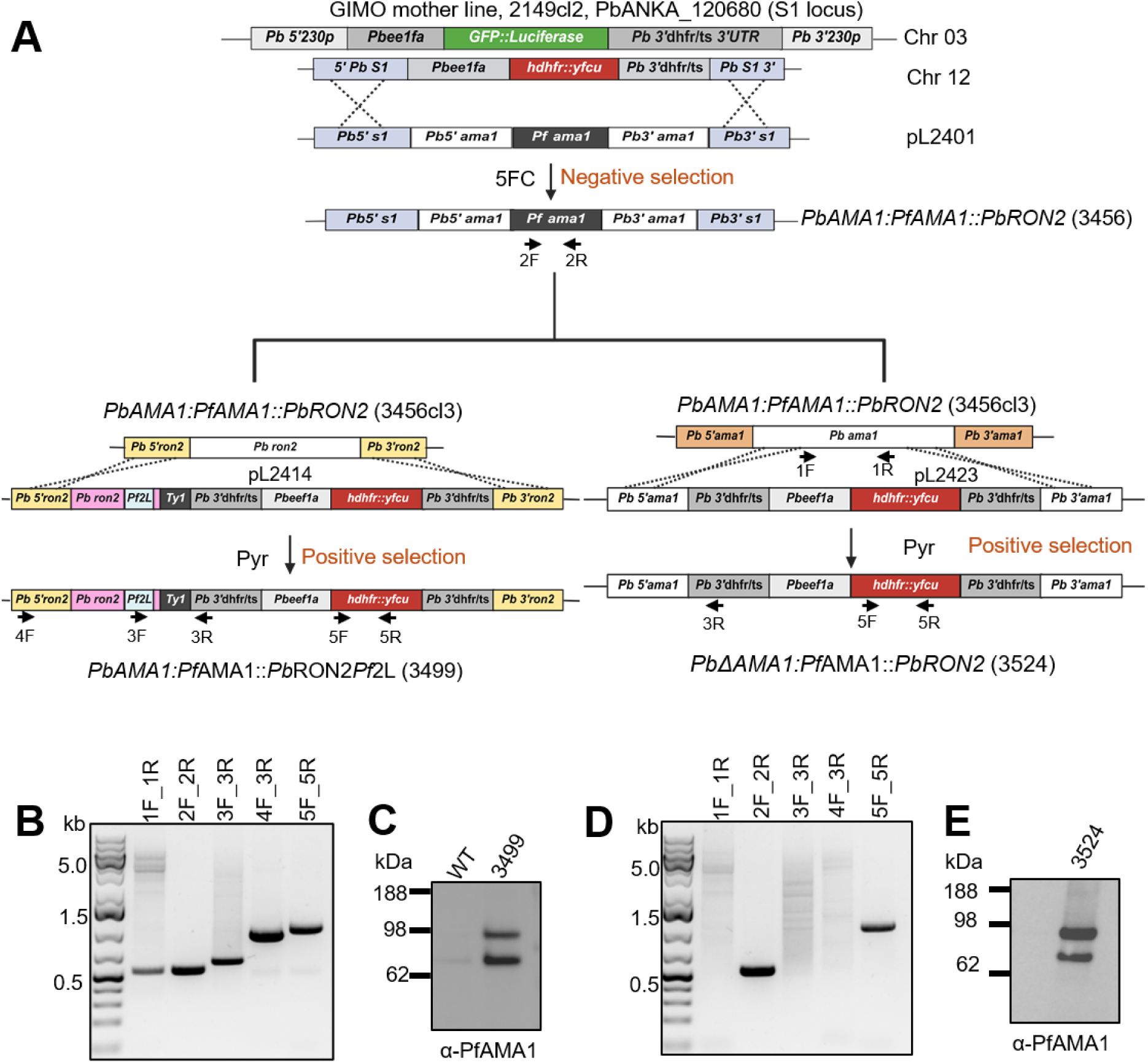
Generation of chimeric *P. berghei* lines expressing *P. falciparum* AMA1 and RON2L. **(A)** Schematic representation of parasite line generation. **Top:** The parental GIMO mother line (2149cl2) contains a GFP–luciferase reporter cassette (green) at the 230p locus and an *hdhfr::yfcu* selection cassette (red) at the *s*1 locus. The Pf*ama1* expression construct (pL2401), containing the *Pfama1* coding sequence (black) flanked by *Pbama1* regulatory untranslated regions (white), was integrated into the *s1* locus by double-crossover recombination, generating line 3456. **Bottom-left:** Replacement of Pb*ron2l* with Pf*ron2l* in line 3456cl3 using construct pL2414, containing *Pbron2* homology regions (yellow), the *Pfron2l* coding sequence (light pink), a C-terminal Ty1 tag and an *hDHFR::yfcu* selection cassette (red) with regulatory sequences (grey and off-white), generating line 3499. **Bottom-right:** Deletion of endogenous *Pbama1* in line 3456cl3 using construct pL2423, containing *PbAMA1* homology regions (white) flanking the *hDHFR::yfcu* selection cassette (red), generating line 3524. Black arrows indicate diagnostic PCR primer positions. **(B)** Diagnostic PCR of line 3499 confirming the wild-type *Pbama1* locus (1F/1R), *Pfama1* integration at the s1 locus (2F/2R), Pbron2l replacement with Pfron2l (3F/3R), and integration junction and selection marker (4F/3R and 5F/5R). **(C)** Immunoblot analysis of PfAMA1 expression in line 3499. **(D)** Diagnostic PCR of line 3524 confirming endogenous *Pbama1* deletion and *Pfama1* integration at the *s1* locus using the corresponding primer sets described above. **(E)** Immunoblot analysis of PfAMA1 expression in line 3524.

We next attempted to replace the endogenous Pb*ron2l* region with Pf*ron2l* in both WT and 3456 parasites. Viable transgenic parasites were readily obtained using line 3456 but were not recovered in our attempt using WT parasites. The resulting line, 3499, had both Pb and Pf AMA1 orthologs and Pb *ron2* containing the Pf*ron2l* sequence (Fig. 1A). Diagnostic PCR and immunoblot analyses confirmed the expected genetic modification and expression of PfAMA1 (Fig. 1B and 1C).

To test whether PfAMA1 could substitute for endogenous PbAMA1 without replacing PbRON2L, we used line 3456, which had been propagated for an extended period while expressing both AMA1 orthologs. These parasites were transfected with a Pb*ama1*-specific homology template to delete the endogenous Pb*ama1* locus (Fig. 1A). Interestingly, viable parasites were recovered, and diagnostic PCR confirmed the deletion of Pb*ama1* (Fig. 1D). Immunoblotting confirmed PfAMA1 expression in these parasites (Fig. 1E). The resulting line, 3524, expressed PfAMA1 as the sole AMA1 ortholog while retaining endogenous PbRON2L. Thus, PfAMA1 could replace endogenous PbAMA1 and support blood-stage growth without replacement of PbRON2L.

### Replacement of PbAMA1 with PfAMA1 supports parasite development but reduces blood-stage growth

We next examined the expression, localization, and ligand-binding properties of PfAMA1 in the transgenic parasites. Immunofluorescence analysis showed that PfAMA1 localized to the apical region of merozoites in both lines 3499 and 3524 (Fig. 2A), consistent with its correct targeting to the micronemes. To determine whether parasite-expressed PfAMA1 retained its ability to bind its cognate ligand, we stained parasites with a recombinant PfRON2L–Fc fusion protein. The punctate staining observed with PfRON2L–Fc (Fig. 2B) indicated that PfAMA1 expressed in *P. berghei* retained its ability to bind PfRON2L.

**Fig. 2.**
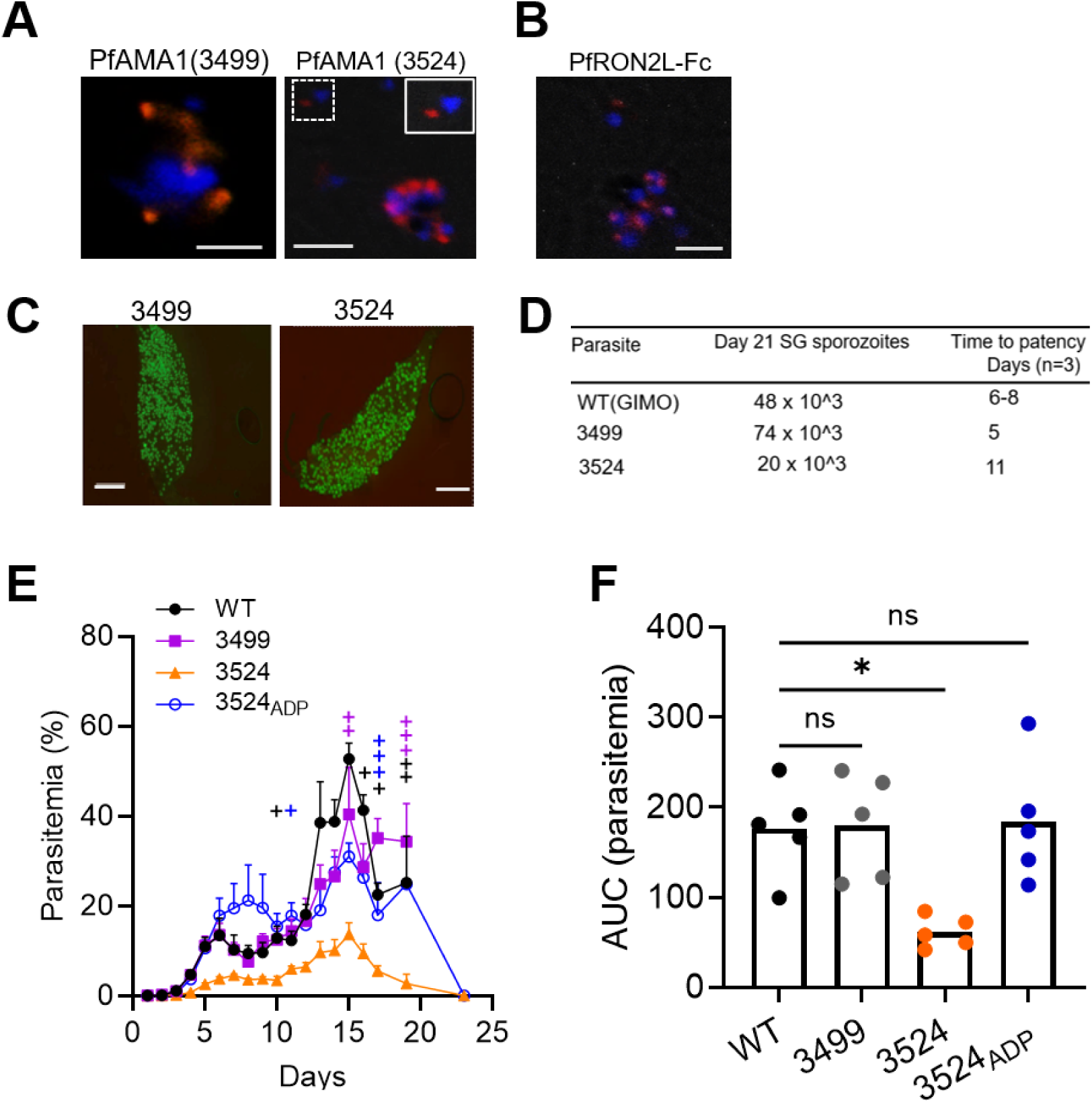
Phenotypic and developmental characterization of transgenic *P. berghei* parasites expressing PfAMA1. **(A)** Immunofluorescence analysis (IFA) of PfAMA1 expression in schizonts of lines 3499 and 3524. The magnified inset shows PfAMA1 localization in individual merozoites of line 3524. Nuclei were counterstained with DAPI (blue). Scale bars = 10 µm. **(B)** IFA showing binding of PfRON2L-Fc (red) to schizonts of line 3524. Nuclei were counterstained with DAPI (blue). Scale bar = 10 µm. **(C)** Representative fluorescence microscopy images of oocysts of lines 3499 and 3524 in the midgut of *Anopheles stephensi* mosquitoes. Scale bars = 200 µm. **(D)** Salivary gland sporozoite yields on day 21 following mosquito infection and time to blood-stage patency following intravenous challenge of mice with 10,000 sporozoites of WT (GIMO), 3499 or 3524 parasites (n = 3 mice per group). **(E)** Blood-stage growth kinetics of WT, 3499, 3524 and 3524_ADP_ parasites in mice. Data are presented as mean ± SEM from five mice per group. **(F)** Area under the parasitemia–time curve (AUC) for the parasite growth kinetics shown in panel E, calculated through day 25. Individual points represent individual mice, and bars indicate group means. ns, not significant; *, *P* < 0.05.

Both lines 3499 and 3524 formed oocysts in *Anopheles stephensi* mosquitoes and produced salivary gland sporozoites (Fig. 2C, D). However, following intravenous challenge with 10,000 sporozoites, the time to blood-stage patency was 6–8 days for WT reference GIMO line, 5 days for line 3499, and 11 days for line 3524 (Fig. 2D). The delayed patency of line 3524 raised the possibility that replacement of PbAMA1 with PfAMA1 affected parasite invasion and/or replication in the mammalian host.

To determine whether the prolonged prepatent period of line 3524 was associated with reduced asexual blood-stage growth, we compared the growth kinetics of the transgenic parasites with those of WT parasites *in vivo* (Fig. 2E). Line 3499, which retained endogenous PbAMA1, exhibited growth kinetics broadly comparable to those of WT parasites. In contrast, line 3524, which expressed PfAMA1 as the sole AMA1 ortholog in the presence of non-cognate PbRON2L, exhibited markedly reduced blood-stage growth. Interestingly, blood-stage growth of line 3524 improved following mosquito passage and prolonged maintenance in mice. Growth of the resulting parasite population, designated 3524_ADP_, was comparable to that of WT and 3499 parasites over the period examined (Fig. 2E, F). These findings demonstrate that PfAMA1 can functionally replace PbAMA1 throughout the parasite life cycle, although the initial replacement was associated with a fitness cost. The subsequent improvement in blood-stage growth without replacement of PbRON2L suggests that parasites may adapt to the species-mismatched AMA1–RON2L pairing.

### Restoration of species-matched AMA1–RON2L pairing in growth-adapted parasites

The reduced growth of line 3524 raised the possibility that the interaction of PfAMA1 with non-cognate PbRON2L compromised parasite fitness. Although growth of 3524 parasites improved without replacement of PbRON2L, we wanted to determine whether replacement of PbRON2L with PfRON2L conferred an additional advantage for parasite growth. To directly assess the contribution of RON2L species specificity, we generated two additional lines from the 3524_ADP_ parasite (Fig. 3A). In line 3600, the endogenous Pb*ron2l* region was replaced with the cognate Pf*ron2l* sequence within a Ty1-tagged chimeric RON2 protein. In line 3601, the endogenous PbRON2L sequence was retained in a similarly modified, Ty1-tagged RON2 protein. Both lines therefore expressed PfAMA1 as the sole AMA1 ortholog but differed in the species origin of the RON2L segment. Diagnostic PCR confirmed the expected genetic configurations (Fig. 3B). Immunoblot analysis detected PfAMA1 and Ty1-tagged RON2 in both lines (Fig. 3C), and sequence analysis supported the identities of the substituted RON2L regions (Fig. S2).

**Fig. 3:**
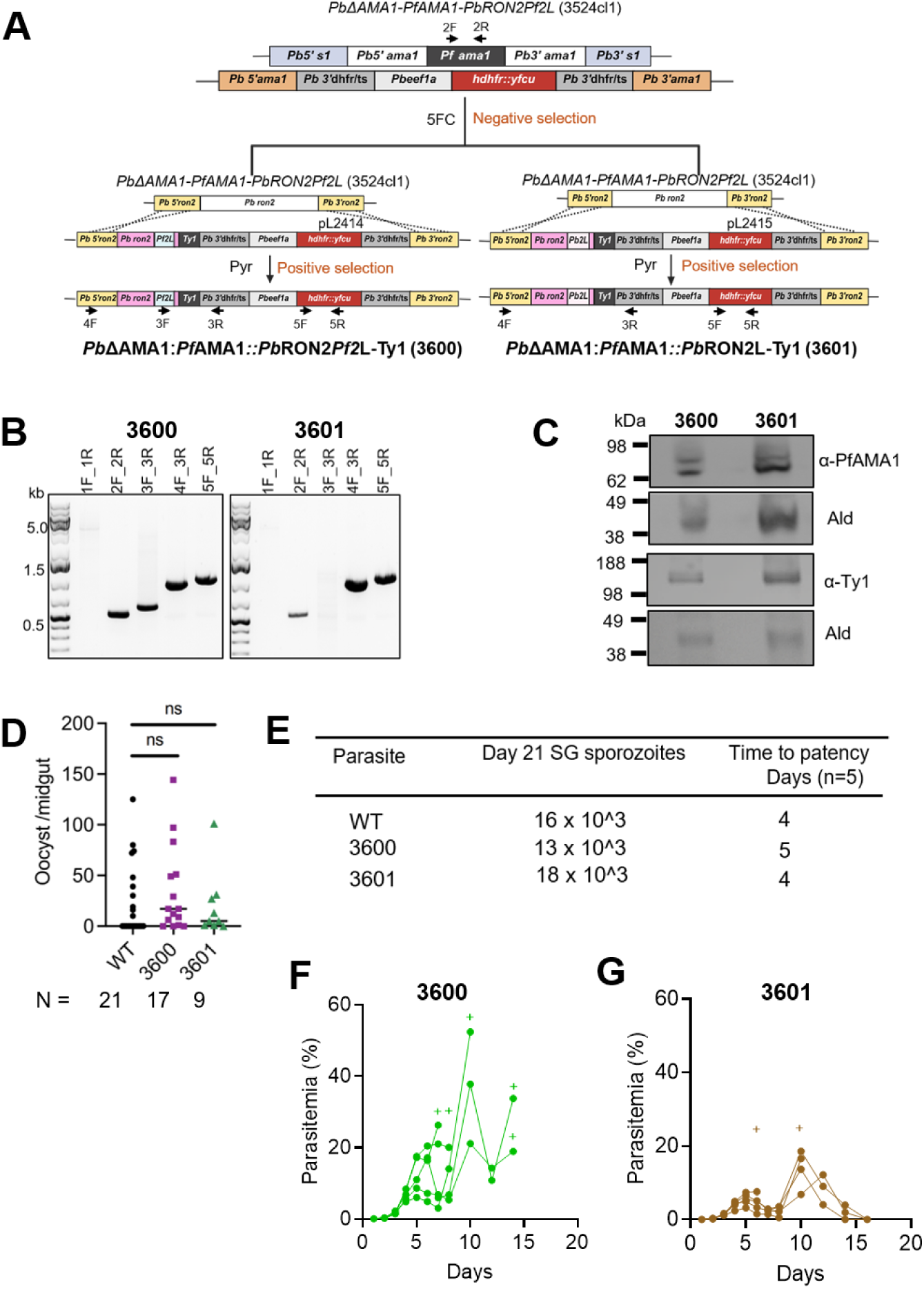
Generation and characterization of *Pb*Δ*ama1*::*Pfama1* parasites harboring PbPf*ron2l* (3600) or PbPb*ron2l* (3601) replacements at the endogenous *Pb*RON2L locus. (A) Schematic of the targeting strategy used to generate lines 3600(left) and 3601(right) from the parental 3524_ADP_ line via homologous recombination with insertion constructs pL2414 (*Pfron2l*-Ty1, light blue) and pL2415 (*Pbron2l*-Ty1, light pink), respectively at the endogenous Pb*ron2* locus. Black arrows show the location of diagnostic PCR primers. (B) Diagnostic PCR analysis of lines 3600 and 3601 using the primer sets described in Fig. 1. **(C)** Immunoblot analysis of PfAMA1 and Ty1-tagged RON2 in lines 3600 and 3601. Aldolase (Ald) was used as a loading control. **(D)** Oocyst counts per mosquito midgut. Each point represents an individual mosquito, and horizontal lines indicate group medians; WT, n = 21; 3600, n = 17; 3601, n = 9). ns, not significant. **(E)** Salivary gland sporozoite yields per mosquito on day 21 and time to blood-stage patency following sporozoite challenge with WT, 3600 or 3601 parasites (n = 5 mice per group). **(F, G)** Blood-stage parasitemia profiles of CD1 mice infected with lines 3600 (F) or 3601 (G) (n = 5 per group). Each line represents an individual mouse. Plus signs (+) indicate the days on which mice succumbed to infection.

Both lines completed mosquito-stage development, with no significant differences in midgut oocyst burdens among WT, 3600, and 3601 parasites (Fig. 3D). Salivary gland sporozoite yields on day 21 were also similar, as were the times to blood-stage patency following sporozoite challenge of mice (Fig. 3E). Thus, in the 3524_ADP_ background, restoration of species-matched AMA1–RON2L pairing did not appreciably alter mosquito-stage development or the time to blood-stage patency.

We next compared blood-stage growth of lines 3600 and 3601 in CD1 mice (n = 5 per group). Interestingly, all five mice infected with line 3600 succumbed to infection, whereas three of five mice infected with line 3601 survived and cleared parasitemia (Fig. 3F, G). Although the difference in survival did not reach statistical significance, the parasitemia profiles of surviving mice infected with 3601 resembled the self-clearing infections observed with the parental line 3524_ADP_ (Fig. 2E). These observations suggest that restoration of species-matched AMA1–RON2L pairing in 3524_ADP_ parasites may increase virulence *in vivo*.

### PfAMA1 preferentially associates with RON2 containing the cognate RON2L sequence

Given the ability of PfAMA1 to function in parasites expressing either RON2L sequence, we next examined whether PfAMA1 exhibited differences in its binding to the two RON2L peptides. In a peptide-binding ELISA, biotinylated PfRON2L bound recombinant 3D7 PfAMA1 in a concentration-dependent manner, approaching a plateau at higher peptide concentrations. By contrast, PbRON2L showed little binding over most of the tested concentration range, with detectable binding primarily at the highest peptide concentration (Fig. 4A). These results demonstrate preferential binding of PfAMA1 to its cognate RON2L peptide.

**Fig. 4:**
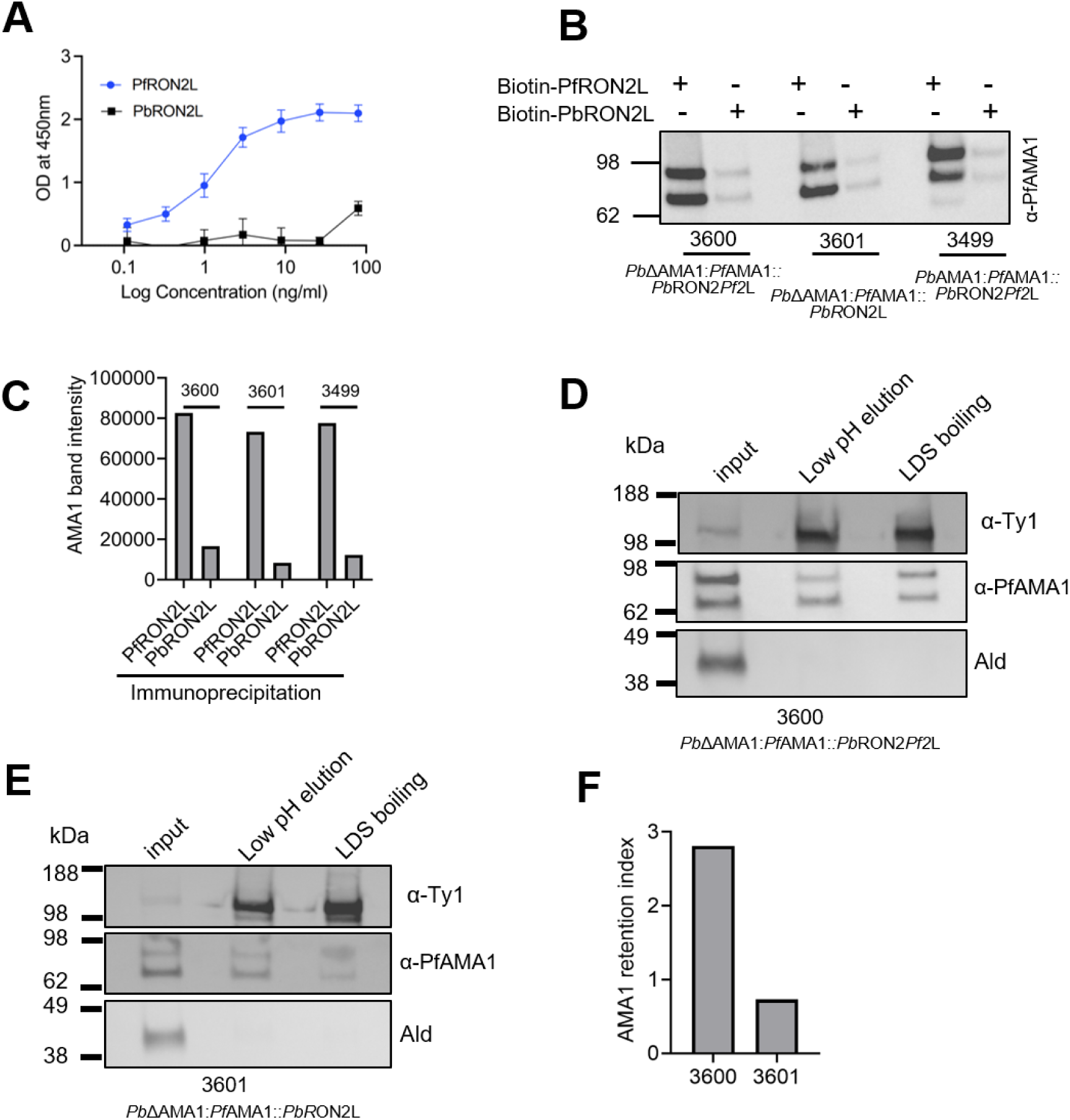
Binding **of PfAMA1 to PbRON2L and PfRON2L. (A)** Dose-dependent binding of biotinylated PfRON2L and PbRON2L peptides to 3D7 AMA1, measured by absorbance at 450 nm (OD₄₅₀). **(B)** Pull-down of PfAMA1 from 3600, 3601, and 3499 lysates with biotinylated PfRON2L and PbRON2L peptides. **(C)** Band intensity quantification of PfAMA1 recovered in the pull-down assay in panel B. **(D-E)** Co-immunoprecipitation of Ty1-tagged PbRON2 or PfRON2 with PfAMA1 from 3600 and 3601 parasite lysates using anti-Ty1-conjugated magnetic beads. Fractions shown include input lysates (lane 1), low-pH eluates (lane 3), and residual bead-bound proteins eluted by boiling in LDS loading buffer (lane 5). Aldolase was used as a specificity control **(F)** Quantification of PfAMA1 band intensity in the low-pH eluate relative to the LDS-boiled eluate for parasite lines 3600 and 3601. PfAMA1 band intensities were normalized to the corresponding Ty1-RON2 signal.

We next examined whether parasite-expressed PfAMA1 exhibited a similar preference using biotinylated RON2L peptides to pulldown PfAMA1 from schizont extracts of lines 3600, 3601, and 3499. PfRON2L recovered substantially more PfAMA1 than PbRON2L from each parasite lysate (Fig. 4B), as confirmed by densitometric analysis (Fig. 4C). Thus, parasite-expressed PfAMA1 retained preferential binding to its cognate RON2L peptide despite its ability to function in parasites expressing non-cognate PbRON2L.

To examine whether the species origin of RON2L influenced the association of PfAMA1 with RON2 in the parasite, we immunoprecipitated Ty1-tagged RON2 from lines 3600 and 3601, expressing cognate PfAMA1–PfRON2L and non-cognate PfAMA1–PbRON2L pairs, respectively. Interestingly, despite the limited binding of PbRON2L peptide to PfAMA1, PfAMA1 co-immunoprecipitated with RON2 from both parasite lines, although substantially more PfAMA1 was recovered from line 3600 than from line 3601 (Fig. 4D, E). Reasoning that weaker protein–protein interactions may be more susceptible to disruption under low-pH conditions, we sequentially recovered the immunoprecipitated proteins by low-pH elution followed by boiling the remaining bead-associated material in LDS buffer. To account for differences in RON2 recovery, the amount of PfAMA1 recovered in each fraction was normalized to the corresponding Ty1-RON2 signal. A greater proportion of PfAMA1 was retained following low-pH elution and subsequently recovered in the LDS fraction from line 3600 than from line 3601 (Fig. 4F), suggesting that the association of PfAMA1 with RON2 containing cognate PfRON2L was less susceptible to dissociation under these conditions. This is more directly supported by the experiments and avoids equating resistance to low-pH dissociation with overall binding affinity.

### Conservation of the AMA1–RON2L binding mode despite differences in local residue interactions

Despite the limited binding of PbRON2L peptide to PfAMA1, PfAMA1 associated with RON2 containing PbRON2L in parasite extracts. We therefore sought to understand how PfAMA1 accommodates the non-cognate PbRON2L sequence by comparing the structures of PbRON2L bound to PbAMA1 and PfAMA1 predicted using AlphaFold 3 (AF3)(29). To assess the agreement between the predicted and experimentally determined structures, we first compared five AF3-predicted structures of the PfAMA1–PfRON2L complex with the crystal structure (PDB: 3ZWZ). The mean Cα root mean square deviations (RMSDs) for AMA1 and RON2L were 0.65 ± 0.08 Å and 0.40 ± 0.03 Å, respectively, and 81.6 ± 2.3% of the intermolecular residue contacts observed in the crystal structure were recovered in the predicted structures (Fig. 5A).

**Fig. 5.**
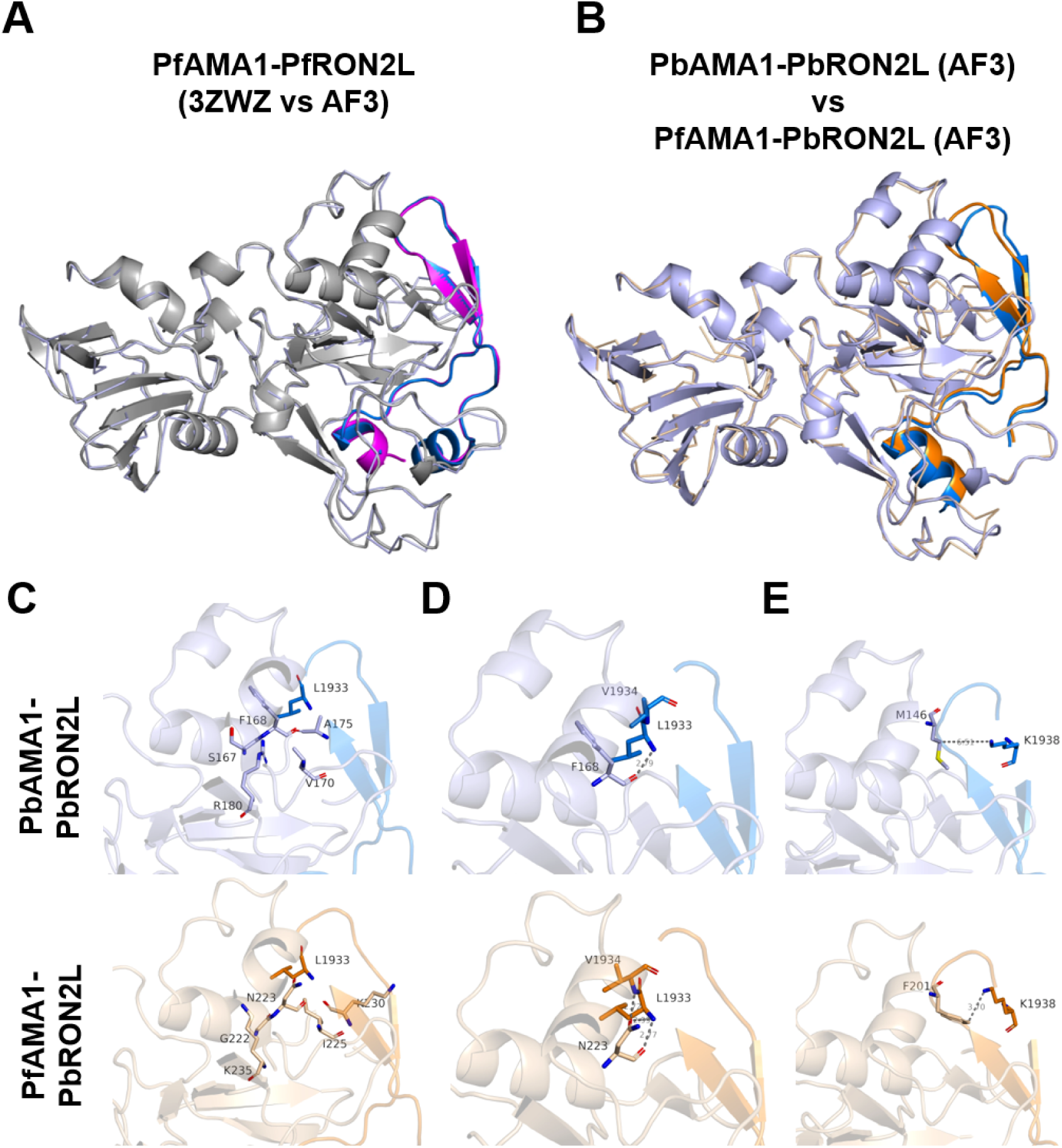
Structural comparison of species-matched and mismatched AMA1–RON2L complexes. **(A)** Superposition of the crystal structure (PDB: 3ZWZ) and the AlphaFold 3 (AF3)-predicted structure of the PfAMA1–PfRON2L complex. **(B)** Superposition of the AF3-predicted structures of the matched PbAMA1–PbRON2L and mismatched PfAMA1–PbRON2L complexes. **(C)** Comparison of the local residue environment of PbRON2L Leu1933 within the binding grooves of PbAMA1 (top) and PfAMA1 (bottom). **(D)** Backbone-mediated interactions involving Leu1933 and additional predicted polar interactions involving PfAMA1 Asn223. **(E)** Differences in the positioning of PbRON2L Lys1938 relative to PbAMA1 Met146 and the corresponding PfAMA1 Phe201 residue. Selected residues are shown as sticks, and dashed lines indicate interatomic distances in Å. Panels B–E show representative AF3-predicted structures.

Comparison of the predicted PbAMA1–PbRON2L and PfAMA1–PbRON2L complexes showed that PbRON2L adopted a similar conformation when bound to either AMA1 ortholog (Fig. 5B). The mean buried interface areas (1,573.2 and 1,578.2 Å^2^, respectively) and numbers of intermolecular residue pairs within 4 Å (78.8 and 77.6, respectively) were also comparable. However, differences were observed in the interactions involving individual residues. In particular, the side chain of PbRON2L Leu1933, which corresponds to Arg2041 in PfRON2L, exhibited approximately 23% less burial in the non-cognate complex than in the cognate complex (65.6 ± 7.9 Å^2^ versus 85.4 ± 1.6 Å^2^; Fig. 5C).

Despite differences in side-chain burial, the backbone-mediated interaction involving Leu1933 was maintained in both complexes. The distance between the backbone nitrogen of Leu1933 and the backbone carbonyl oxygen of PbAMA1 Phe168 was 2.79 Å, compared with 2.77 Å for the corresponding Asn223 residue in PfAMA1 (Fig. 5D). In addition, the side-chain carbonyl oxygen of PfAMA1 Asn223 was within hydrogen-bonding distance of the backbone nitrogen atoms of Leu1933 and Val1934 (2.99 Å and 2.72 Å, respectively), suggesting additional polar interactions in the non-cognate complex. Differences were also observed in the positioning of PbRON2L Lys1938 relative to PbAMA1 Met146 and the corresponding PfAMA1 Phe201 residue, with minimum interatomic distances of 6.51 Å and 3.70 Å, respectively (Fig. 5E). Together, these structural predictions suggest that conservation of the overall binding mode and backbone-mediated interactions may allow PfAMA1 to accommodate non-cognate PbRON2L. Differences in the interactions involving individual residues, particularly Leu1933, may contribute to the limited binding of PbRON2L peptide to PfAMA1.

### Changes in expression of invasion-associated genes accompany recovery of parasite growth

To investigate potential adaptive changes associated with recovery of parasite growth despite species-mismatched AMA1–RON2L pairing, we compared the transcriptional profiles of schizont-enriched preparations of the slow-growing line 3524, its growth-adapted derivative 3524_ADP_ and line 3600, which was generated from 3524_ADP_ by replacing PbRON2L with PfRON2L. Schizonts were enriched following *ex vivo* maturation of blood-stage parasites obtained from three independently infected mice per parasite line. Principal component analysis showed separation of the three parasite lines, with the first principal component accounting for 69.6% of the variance and separating 3524 from both 3524 _ADP_ and 3600 (Fig. 6A). Differential expression analysis identified 1,176 differentially expressed genes between 3524 _ADP_ and 3524 (680 higher and 496 lower) and 741 between 3600 and 3524 (533 higher and 208 lower). In contrast, fewer genes were differentially expressed between 3600 and 3524_ADP_ (223 higher and 251 lower; FDR < 0.05; Fig. 6B).

**Fig. 6.**
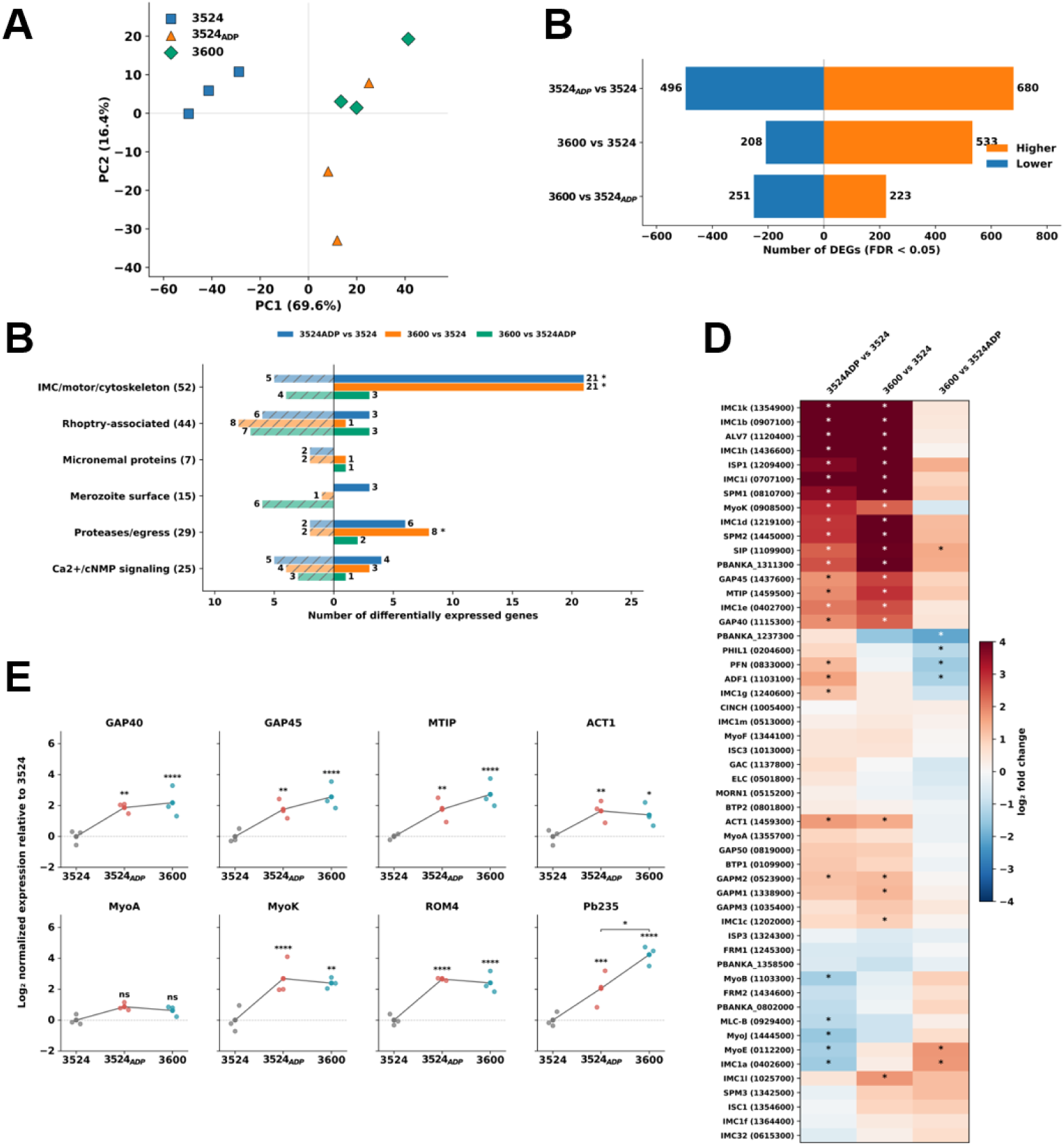
Transcriptional changes in invasion-associated genes accompany recovery of parasite growth despite species-mismatched AMA1–RON2L pairing. (A) Principal component analysis of RNA-seq profiles of schizont-enriched preparations of 3524, 3524_ADP_ and 3600 parasites (three biological replicates per line). (B) Numbers of significantly upregulated and downregulated genes in the indicated parasite-line comparisons (DESeq2; FDR < 0.05). (C) Functional enrichment analysis of significantly upregulated genes within six functional categories comprising 172 genes associated with merozoite structure, invasion and egress. Statistical significance was determined using a one-sided Fisher’s exact test with Benjamini–Hochberg correction. (D) Heatmap of log₂ fold changes in expression of 52 IMC/motor/cytoskeleton-associated genes across the indicated parasite-line comparisons. Genes were grouped by hierarchical clustering. (E) Relative expression of selected invasion-associated genes, displayed as log₂-transformed normalized expression centered on the mean expression of line 3524. Individual points represent biological replicates, and horizontal lines indicate group means. Statistical significance was determined using DESeq2. ns, not significant; *, adjusted *P* < 0.05; **, adjusted *P* < 0.01; ***, adjusted *P* < 0.001; ****, adjusted *P* < 0.0001.

Given their potential contribution to the observed differences in parasite growth, we focused our analysis on 172 egress/invasion-related genes (Table S1). Interestingly, genes encoding components of the inner membrane complex (IMC), motor machinery and cytoskeleton were significantly enriched among genes showing increased expression in both 3524_ADP_ and 3600 relative to 3524 (odds ratios = 4.52 and 6.02; adjusted *P* = 8.93 × 10⁻⁶ and 2.55 × 10⁻⁷, respectively; Fig. 6C). Of the 52 genes in this category, 21 were significantly upregulated in 3524_ADP_ and 21 in 3600 relative to 3524, with 18 genes common to both comparisons. In contrast, only three genes showed significantly higher and four showed lower expression in 3600 relative to 3524_ADP_ (Fig. 6C,D). Protease/egress-associated genes were also significantly enriched among genes showing increased expression in 3600 relative to 3524 (adjusted *P* = 0.047).

Among components of the IMC and actomyosin motor machinery, *gap40, gap45, mtip, act1 and myok* showed significantly higher expression in both 3524_ADP_ and 3600 relative to 3524, whereas the increase in *myoa* expression was not statistically significant. Other invasion-associated genes showing increased expression in both lines included the intramembrane serine protease *rom4* and a member of the *pb235* reticulocyte-binding protein family (PBANKA_0900900). Interestingly, expression of this *pb235* family member was further increased in 3600 relative to 3524_ADP_ (log₂ fold change = 1.98, FDR = 0.0104; Fig. 6E).

Since the schizont-enriched preparations could also contain gametocytes that cannot be separated fully by nycodenz-density gradient centrifugation, we repeated the analysis after adjusting for expression of a curated set of 92 sexual-stage-associated marker genes (Table S2). Separation of 3524 from 3524_ADP_ and 3600 was retained in the adjusted principal component analysis (Fig. S3A). Similarly, significant enrichment of IMC/motor/cytoskeleton-associated genes among genes showing increased expression in both 3524_ADP_ and 3600 relative to 3524 was retained following adjustment (Fig. S3B). Thus, recovery of parasite growth in 3524_ADP_ was associated with increased expression of several genes encoding components of the invasion machinery. Many of these changes were retained following replacement of PbRON2L with PfRON2L.

### Evaluation of PfAMA1-targeted vaccines using chimeric *P. berghei* parasites

To determine whether the chimeric parasites could be used to evaluate the protective efficacy of PfAMA1-targeted vaccines *in vivo*, BALB/c mice (n = 14) were immunized with the recombinant 3D7 PfAMA1–PfRON2L complex three times at three-week intervals, using complete Freund’s adjuvant (CFA) for the primary immunization and incomplete Freund’s adjuvant (IFA) for the two booster immunizations (Fig. 7A). All vaccinated mice developed PfAMA1-specific antibodies following the primary immunization, with a substantial increase in antibody titers following the first boost (Fig. 7B). Following the final immunization, vaccinated mice were assigned to three groups for challenge with WT (n = 4), 3524_ADP_ (n = 5) or 3600 (n = 5) parasites. Vaccinated and naïve control mice were challenged with 2,500 iRBCs, and parasitemia was monitored over the course of infection.

**Fig. 7.**
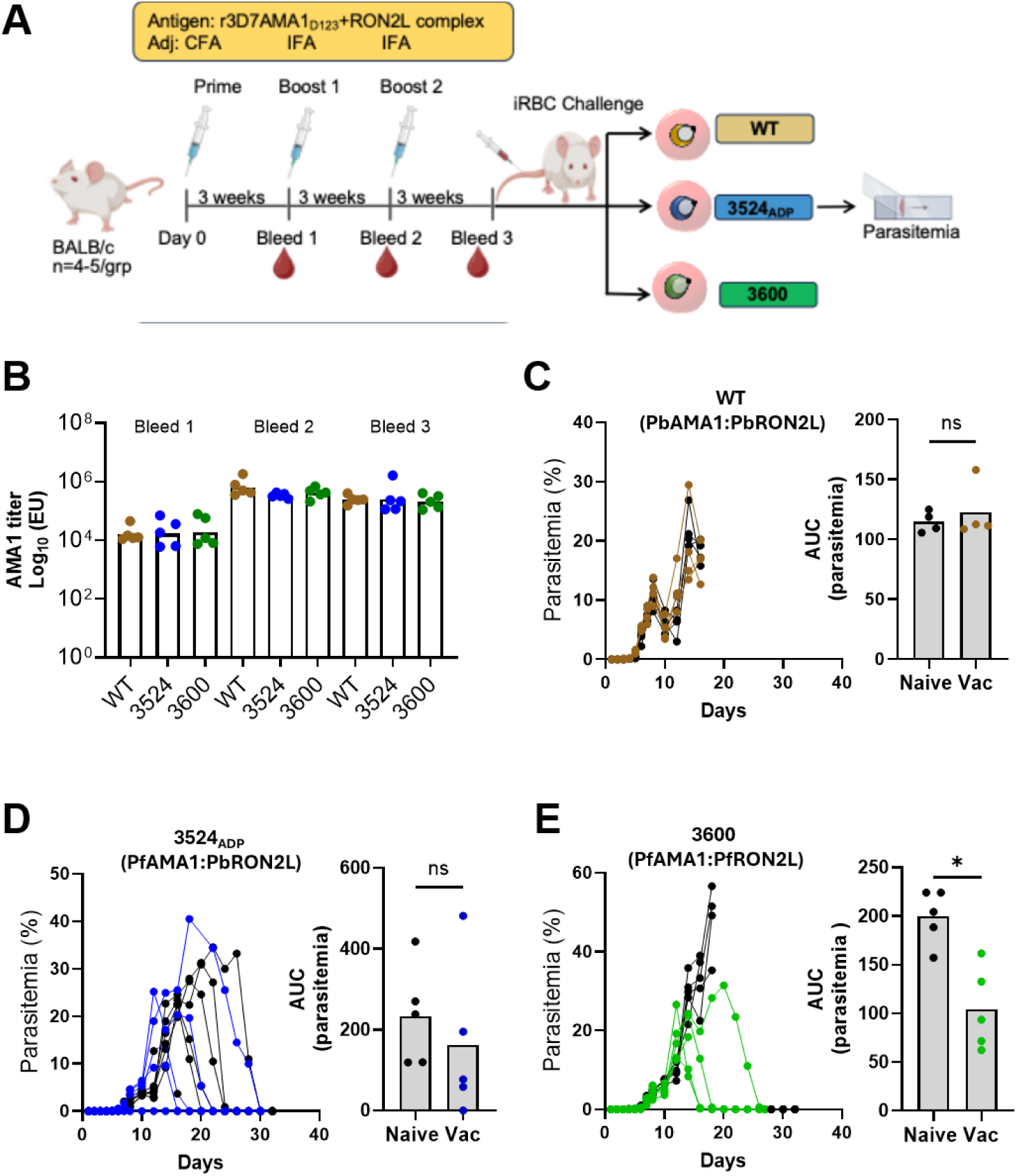
Evaluation of PfAMA1-targeted vaccine efficacy using chimeric *P. berghei* parasites. **(A)** Schematic of the immunization and challenge regimen. BALB/c mice (n = 14) were immunized with the recombinant 3D7 PfAMA1–PfRON2L complex three times at three-week intervals using complete Freund’s adjuvant (CFA) for the primary immunization and incomplete Freund’s adjuvant (IFA) for the two boosts. Blood samples were collected three weeks after each immunization (Bleeds 1–3). **(B)** PfAMA1-specific antibody titers following each immunization, grouped according to the parasite line used for subsequent challenge. Individual points represent individual mice. **(C–E)** Parasitemia profiles (left) and area under the parasitemia–time curve (AUC; right) of naïve and vaccinated mice challenged with 2,500 iRBCs of WT (C), 3524_ADP_ (D) or 3600 (E) parasites. Each line represents an individual mouse. Black lines represent naïve mice, and brown, blue and green lines represent vaccinated mice challenged with WT (n = 4), 3524_ADP_ (n = 5) and 3600 (n = 5) parasites, respectively. AUC was calculated through day 16 for WT, day 30 for 3524ADP and day 18 for 3600, corresponding to the day on which the last naïve mouse in each group succumbed to infection or cleared parasitemia. Individual points in the AUC plots represent individual mice, and bars indicate group means. Statistical significance was determined using an unpaired *t*-test. ns, not significant; *, *P* < 0.05.

As expected, vaccination with the PfAMA1–PfRON2L complex had no appreciable effect on the growth of WT parasites expressing PbAMA1, with both vaccinated and naïve mice succumbing to infection and no significant difference in cumulative parasite burden between the two groups (Fig. 7C). In contrast, following challenge with 3524_ADP_ parasites, which establish self-clearing infections in naïve BALB/c mice, vaccinated mice generally cleared parasites earlier than naïve controls, although the reduction in cumulative parasite burden was not statistically significant (Fig. 7D). Interestingly, one vaccinated mouse, which had the highest pre-challenge PfAMA1-specific antibody titer within this group, did not develop detectable parasitemia throughout the monitoring period.

In contrast, all vaccinated mice challenged with line 3600 cleared the infection, whereas all naïve mice succumbed to infection. Cumulative parasite burden was significantly lower in vaccinated mice than in naïve controls (Fig. 7E). These findings demonstrate the utility of line 3600 as a stringent challenge model for evaluating the protective efficacy of PfAMA1-targeted vaccines against blood-stage malaria.

## Discussion

In this study, we show that PfAMA1 can replace endogenous PbAMA1 and support development and propagation of *P. berghei* parasites without replacement of PbRON2L. This was somewhat unexpected given the strong preference of PfAMA1 for PfRON2L in peptide-binding assays. Although species-matched AMA1–RON2L pairing is not essential for parasite propagation, it may be important for efficient invasion and parasite growth *in vivo*.

Parasites expressing PfAMA1 in place of PbAMA1 (3524) initially grew slowly and showed delayed patency following sporozoite challenge. This raised the possibility that the interaction of PfAMA1 with PbRON2L was less efficient in supporting invasion. However, replacement of PbAMA1 with PfAMA1 could also affect its interactions with other parasite proteins. Interestingly, growth of these parasites improved following mosquito passage and prolonged maintenance in mice without replacement of PbRON2L. Whether this was due to selection of parasites with compensatory genetic or transcriptional changes remains to be determined.

To examine whether species-matched AMA1–RON2L pairing conferred an additional advantage for parasite growth, we generated lines 3600 and 3601 from the growth-adapted 3524_ADP_ population. We did not observe appreciable differences in mosquito-stage development or time to blood-stage patency between the two lines. Interestingly, all five mice infected with 3600 succumbed to infection, whereas three of five mice infected with 3601 survived. This suggests that, even after recovery of growth in parasites expressing species-mismatched AMA1–RON2L, restoration of species-matched pairing may confer an additional advantage *in vivo*. Lethal infections were also observed with WT and 3499 parasites, which contain species-matched PbAMA1-PbRON2L. Despite the ability of PfAMA1 to associate with RON2 containing either RON2L sequence, substantially more PfAMA1 was recovered from parasites expressing PfRON2L. The association of PfAMA1 with RON2 containing PfRON2L was also less susceptible to dissociation under low-pH elution conditions. Although these experiments do not directly measure binding affinity, they suggest that species-matched AMA1–RON2L pairing may favor a more stable association of AMA1 with the RON complex.

The predicted structures of PbRON2L bound to PbAMA1 and PfAMA1 showed a similar mode of binding despite differences in the interactions involving individual residues. Interestingly, although the side chain of PbRON2L Leu1933 was less buried in the binding groove of PfAMA1, a backbone-mediated interaction was retained and additional polar interactions with PfAMA1 Asn223 were predicted. Whether these additional interactions compensate for the reduced burial of Leu1933 would be interesting to examine experimentally.

An interesting observation from our RNA-seq analysis was the increased expression of several genes encoding components of the IMC and actomyosin motor machinery in 3524_ADP_ relative to 3524. Given the role of the actomyosin motor in generating the force required for merozoite invasion, it is possible that increased expression of components of this machinery helps compensate for a defect in invasion associated with replacement of PbAMA1. We also observed increased expression of *rom4*, a rhomboid protease implicated in the processing of merozoite surface proteins(30, 31), and a member of the *pb235* family of erythrocyte-binding proteins. Whether changes in AMA1 processing or erythrocyte recognition also contribute to improved parasite growth remains to be determined.

Many of the genes showing increased expression in 3524_ADP_ relative to 3524 were also expressed at higher levels in 3600. In contrast, relatively few IMC/motor-associated genes were differentially expressed between 3524_ADP_ and 3600. Since 3600 was generated from 3524_ADP_, it appears that many of the transcriptional changes associated with recovery of parasite growth were retained following replacement of PbRON2L with PfRON2L. Interestingly, expression of a member of the *pb235* family (PBANKA_0900900) was further increased in 3600 relative to 3524_ADP_. Further studies are needed to determine whether the observed changes in transcript levels are accompanied by changes in protein abundance and whether increased expression of components of the invasion machinery contributes to improved parasite growth.

One of the objectives of this study was to develop an *in vivo* model for evaluating vaccines targeting PfAMA1. Vaccination with the PfAMA1–PfRON2L complex generally resulted in earlier parasite clearance in mice challenged with 3524ADP, with one vaccinated mouse remaining below detectable levels of parasitemia throughout the observation period. Thus, despite the self-clearing nature of infection in naïve mice, line 3524ADP provides a useful model for evaluating vaccine-mediated control of parasite growth and clearance. Interestingly, unlike 3524ADP, line 3600 established lethal infections in naïve BALB/c mice. Protection against otherwise lethal infection with line 3600, together with the lack of appreciable protection against WT parasites, provides proof of concept for the utility of this model in evaluating PfAMA1-targeted vaccines.

The availability of such a model provides an opportunity to evaluate and prioritize next-generation PfAMA1-targeted vaccines, including structure-guided immunogens such as AMA1–RON2L fusion proteins and vaccine candidates designed to overcome the extensive allelic polymorphism of PfAMA1. For example, immunization with antigens representing PfAMA1 alleles distinct from that expressed by the chimeric parasites would allow assessment of heterologous protection *in vivo*. The model could also facilitate comparative evaluation of different vaccine formulations and platforms, including protein- and mRNA-based vaccines. Thus, this small-animal challenge model could serve as an important intermediate between *in vitro* functional assays and more resource-intensive nonhuman primate challenge studies, facilitating the prioritization of promising vaccine candidates for clinical development.

In summary, our findings reveal unexpected functional plasticity of the AMA1–RON2L interface and identify transcriptional changes in components of the invasion machinery associated with recovery of parasite growth despite non-cognate AMA1–RON2L pairing. Importantly, the chimeric parasites expressing PfAMA1 and PfRON2L provide a stringent small-animal model for evaluating the protective efficacy of PfAMA1-targeted vaccines against blood-stage malaria.

## Methods

### Experimental animals and *P. berghei* GIMO parasite line

Outbred female CD1 (6–7 weeks old) and Swiss Webster (4–5 weeks old) mice, and BALB/c (5-6 weeks old) female mice (Charles River) were used in this study. Animal experiments performed at Johns Hopkins University were approved by the Johns Hopkins Animal Care and Use Committee (ACUC) under protocol MO25H223. Experiments performed at Leiden University Medical Center (LUMC) were conducted in accordance with the Dutch Experiments on Animals Act (WoD, 2014) and EU Directive 2010/63/EU under license AVD1160020171625, approved by the Animal Experiments Committee Leiden.

*P. berghei* ANKA GIMO mother line (2149cl2; RMgm-4434; https://pberghei.eu/)(28) was used as the parental line for subsequent genetic modifications. This line constitutively expresses a GFP–luciferase fusion protein under the control of the *P. berghei* elongation factor 1-alpha (*eef1α*; PBANKA_1133300) promoter, integrated into the silent *p230* locus on chromosome 3 (PBANKA_0306000). It also carries the positive-negative selectable marker(32) *hdhfr::yfcu*, encoding human dihydrofolate reductase and yeast cytosine deaminase–uracil phosphoribosyltransferase, integrated into the silent *s*1 (PBANKA_1206800) locus.

### Generation of transgenic parasite lines

#### Generation of the Pbama1:pfama1::pbron2 (line 3456) and Pbama1: Pfama1::Pbron2Pf2l (line 3499) parasites (Leiden lab)

To generate a *P. berghei* line expressing PfAMA1 in addition to endogenous PbAMA1, the GIMO mother line (2149cl2)(28) was transfected with DNA construct pL2401. The construct contains the *Pfama1* expression cassette flanked by the 5′ (-998 to -1bp) and 3′ (*1 to *948) regulatory sequences of Pb*ama1* and *s1*-specific homology arms, enabling integration into the *s1* locus through double-crossover homologous recombination. The construct was linearized with HindIII and ScaI and used for transfection following established *P. berghei* transfection procedures(33).

Briefly, blood from 4-5 mice infected with the GIMO parasite were collected when parasitemia and put into culture. Schizonts matured overnight *in vitro* were purified using a 55% Nycodenz-PBS gradient and electroporated with 5–10 µg of linearized DNA in 100 µL of Nucleofector solution 88A6 using program U33 on an Amaxa Nucleofector(33). Transfected parasites were immediately injected intravenously into naïve mice, followed by *in vivo* negative selection with 5-fluorocytosine (5-FC; 1 mg/mL) administered in the drinking water. This selected for parasites in which the hdhfr::yfcu selectable marker at the s1 locus was replaced by the Pf *ama1* expression cassette. Selected parasites were cloned by limiting dilution, and integration of the Pf*ama1* expression cassette was confirmed by diagnostic PCR. Clone 3456cl3 was used for subsequent genetic modifications.

To generate a parasite line expressing both PbAMA1 and PfAMA1 in which the endogenous Pb *ron2l* sequence was replaced with Pf*ron2l*, DNA construct pL2414 was generated. A 732-bp 5′ homology arm (bp 5005–5736) corresponding to the C-terminal region of Pb*ron2* (PBANKA_1315700) was amplified by PCR using primers 2500 and 2501 (Table S3). A synthetic DNA fragment containing a 38-bp overlap with the 3′ end of the homology arm was incorporated into the construct. This fragment encoded a 47-amino-acid Pf*ron2l* sequence (residues 2021–2067 of PF3D7_1452000, 3D7 strain), followed by a recodonized sequence encoding 122 amino acids of the downstream region of Pb*ron2*. A C-terminal 2×Ty1 tag was introduced into the modified Pb*ron2* allele, followed by an hdhfr::yfcu selectable marker cassette under the control of the EEF1α promoter. The construct was linearized with HindIII and NotI and used to transfect parasites of line 3456cl3 as described above. Transgenic parasites were selected by administration of pyrimethamine in the drinking water of mice and cloned by limiting dilution to obtain line 3499cl5.

#### Generation of the PbΔama1:Pfama1::Pbron2 (line 3524) parasite (at Leiden)

To generate a *P. berghei* line expressing PfAMA1 in place of endogenous PbAMA1, parasites of line 3456cl3 were transfected with the *Pbama1* deletion construct pL2423 (PlasmoGEM clone PbGEM-534883, https://plasmogem.umu.se), linearized with NotI, following established *P. berghei* transfection procedures(33). Transgenic parasites were selected *in vivo* by administration of pyrimethamine in the drinking water of mice. Deletion of endogenous *Pbama11* was confirmed by diagnostic PCR, and selected parasites were cloned by limiting dilution to obtain line 3524cl1.

#### Generation of the growth-adapted parasite 3524_ADP_ (at Johns Hopkins)

Parasites of line 3524cl1 were transmitted through *Anopheles stephensi* mosquitoes, and salivary gland sporozoites were used to establish blood-stage infections in mice. Following mosquito transmission and subsequent maintenance by serial blood passage in mice, parasites exhibiting improved blood-stage growth were obtained. These parasites are hereafter referred to as 3524_ADP_ and were used for subsequent genetic modifications and phenotypic characterization.

#### Generation of the PbΔama1:Pfama1::PbRON2Pf2L-Ty1 (line 3600) and PbΔama11:Pfama1::Pbron2l-Ty1 (line 3601) parasite (at Johns Hopkins)

To generate parasite lines expressing PfAMA1 together with either species-matched PfRON2L or species-mismatched PbRON2L, parasites of line 3524_ADP_ were subjected to negative selection with 5-FC (1 mg/mL) over six cycles of blood passage in mice. Loss of the selectable marker was confirmed by diagnostic PCR. Parasites were subsequently transfected with 10 µg of linearized DNA construct pL2414, described above, or pL2415, which was similar to pL2414 but retained the endogenous Pb*ron2l* sequence. Transgenic parasites were selected *in vivo* by administration of pyrimethamine (70 mg/L) in the drinking water of mice and cloned by limiting dilution to obtain lines 3600cl1 and 3601cl1, expressing PfAMA1 together with Ty1-tagged PbRON2 containing either PfRON2L or PbRON2L, respectively.

### Diagnostic PCR and Sanger sequencing

Genomic DNA was isolated from infected blood using the DNeasy Blood & Tissue Kit (Qiagen; 69504) according to the manufacturer’s instructions. Modification of the target loci was confirmed by diagnostic PCR using the primer pairs listed in Table S3 PCR products were resolved on 1% agarose gels and visualized using a G:BOX Chemi XRQ gel documentation system (Syngene). PCR products were purified using the Monarch DNA Gel Extraction Kit (New England Biolabs; T1120S) and subjected to Sanger sequencing. Sequences were aligned with the expected modified locus sequences and the *P. berghei* reference genome available in PlasmoDB.

### Schizont enrichment and Western blot analysis

Infected blood (6–10% parasitemia), containing predominantly trophozoites and early schizonts, was collected in heparinized tubes, diluted in 25 mL of RPMI-1640 medium supplemented with 20% fetal bovine serum and incubated at 37°C with gentle shaking for 16–23 h. Schizont maturation was confirmed by Giemsa staining, and schizonts were enriched using a 55% Nycodenz density gradient. Enriched schizonts were treated with 0.05% (w/v) saponin in PBS containing phenylmethylsulfonyl fluoride (PMSF) and protease inhibitors (Thermo Fisher Scientific; A32963), washed and resuspended in LDS sample buffer. Approximately 10⁷ schizonts per sample were heated at 95°C for 7 min, separated by SDS-PAGE and transferred onto PVDF membranes by wet transfer (110 V, 75 min).

Membranes were blocked with 3% (w/v) milk in TBS-T for 1 h at room temperature and incubated overnight at 4°C with mouse monoclonal anti-Ty1 antibody (1:1,000; Invitrogen; MA5-23513) or in-house-generated polyclonal rat anti-PfAMA1 serum. Following washing, membranes were incubated for 1 h at room temperature with the corresponding HRP-conjugated secondary antibodies (1:1,000). Chemiluminescent signals were developed using SuperSignal West Pico PLUS substrate (Thermo Fisher Scientific; 34580), visualized using a G:BOX Chemi XRQ system (Syngene) and quantified using ImageJ.

### Immunofluorescence microscopy

Blood smears prepared from infected mice were fixed with 2.5% paraformaldehyde and 0.01% glutaraldehyde for 10 min at room temperature and washed three times with PBS. Samples were permeabilized and blocked for 1 h at room temperature in PBS containing 2% BSA and 0.1% Triton X-100, followed by overnight incubation at 4°C with mouse anti-PfAMA1 serum or recombinant PfRON2L-Fc. Following three washes with PBS, samples were incubated with the corresponding fluorophore-conjugated anti-mouse or anti-human IgG secondary antibodies (1:1,000). Samples were washed and mounted using Vectashield mounting medium containing DAPI (Vector Laboratories; H-1200). Images were acquired using a Leica DMi8 automated inverted fluorescence microscope.

### Blood-stage parasite growth kinetics

Groups of five Swiss webster mice (Fig 2) or CD1 (Fig. 3) were infected intravenously with 1 × 10⁶ infected red blood cells (iRBCs) of the respective parasite lines. Beginning one day post-infection, parasitemia was monitored by microscopic examination of Giemsa-stained thin blood smears prepared from tail blood, with at least 2,000 erythrocytes counted per smear. Monitoring continued until parasitemia cleared or mice reached humane endpoint criteria. Parasite growth was compared by plotting parasitemia over time and calculating the area under the parasitemia–time curve (AUC) for individual mice.

### Mosquito infection, oocyst quantification, salivary gland infectivity and mouse challenge

Infected mice with 1–2% gametocytemia were anesthetized and used to feed starved, 10-day-old *Anopheles stephensi* mosquitoes. Blood-fed mosquitoes were separated from unfed mosquitoes and maintained until dissection. At 10 days post-feeding, mosquito midguts were dissected, stained with 0.2% mercurochrome and examined by bright-field microscopy to determine the number of oocysts per midgut. Alternatively, GFP-expressing oocysts were visualized in dissected midguts by fluorescence microscopy.

At 21 days post-feeding, salivary glands were dissected from infected mosquitoes and disrupted in HBSS by passage through an insulin syringe. Sporozoites were counted using a hemocytometer and injected intravenously into mice at the doses indicated in the corresponding figure legends. Blood-stage parasitemia was monitored daily by microscopic examination of Giemsa-stained thin blood smears. Time to blood-stage patency was defined as the first day on which parasites were detected, with their presence confirmed on the following two consecutive days.

## Peptide synthesis

Biotin-conjugated PfRON2L and PbRON2L peptides were synthesized by LifeTein (South Plainfield, NJ, USA). Peptide identity and purity were assessed by mass spectrometry and high-performance liquid chromatography, respectively. All peptides used in this study were greater than 95% pure.

## Enzyme-linked immunosorbent assay (ELISA)

Immulon 4 HBX flat-bottom 96-well plates (Thermo Fisher Scientific; 3855) were coated overnight at 4°C with recombinant 3D7 PfAMA1 (0.5 µg/mL) and blocked with SuperBlock Blocking Buffer in PBS (Thermo Fisher Scientific). To assess the binding of PfAMA1 to PfRON2L and PbRON2L, plates were incubated for 1 h with threefold serial dilutions of biotin-conjugated PfRON2L or PbRON2L peptides, starting at 800 ng/mL. Following washing, bound peptides were detected by incubation with streptavidin-HRP (1:10,000) for 1 h.

To determine PfAMA1-specific antibody titers, plates were incubated with serial dilutions of individual mouse sera, and bound antibodies were detected using an HRP-conjugated anti-mouse IgG secondary antibody. Following washing, plates were developed with BioFX TMB substrate (Surmodics) for 10 min, and the reaction was stopped using BioFX 450 nm Liquid Nova-Stop Solution (Surmodics). Absorbance was measured at 450 nm using a FLUOstar Omega plate reader (BMG LABTECH). ELISA units were assigned to the reference standard as the reciprocal of the dilution generating an OD_450_ of 1.0, and sample endpoint titers were interpolated against the resulting standard curve.

## Peptide pull-down and co-immunoprecipitation assays

Approximately 10⁷ mature schizonts were enriched as described above and treated with 0.05% saponin containing protease inhibitors to release parasites from erythrocytes. Parasite pellets were lysed on ice for 30 min in lysis buffer containing 1% Triton X-100, 100 mM Tris-HCl, 150 mM NaCl, 0.5 mM EDTA and 1× protease inhibitor cocktail, with intermittent vortexing. Lysates were centrifuged at 3,000 × *g* for 5 min at 4°C, and the supernatants were collected.

For peptide pull-down assays, PureProteome Streptavidin Magnetic Beads (0.5 mg; Sigma; LSKMAGT) were incubated with 300 pmol of biotinylated PfRON2L or PbRON2L peptide for 4 h at 4°C. The beads were washed with 2 M urea in TBS to remove unbound peptides and incubated overnight with parasite lysates. Following washing, bound proteins were eluted using low-pH elution buffer (pH 2.5) and immediately neutralized with Tris-HCl (pH 9.5).

For co-immunoprecipitation assays, parasite lysates from lines 3600 and 3601 were incubated overnight with Dynabeads conjugated to mouse monoclonal anti-Ty1 antibody (20 µg/mL). Unbound fractions were collected, and the beads were washed three times. Bound proteins were first eluted by incubation with low-pH elution buffer for 5 min on ice. Proteins remaining associated with the beads following low-pH elution were subsequently recovered by heating the beads in LDS sample buffer at 95°C for 7 min.

Samples were analyzed by SDS-PAGE and Western blotting as described above. PfAMA1 was detected using rat anti-PfAMA1 serum (1:1,000), followed by an HRP-conjugated anti-rat secondary antibody (1:1,000). For co-immunoprecipitation assays, membranes were first probed with anti-Ty1 antibody (1:1,500), followed by an HRP-conjugated anti-mouse secondary antibody (1:1,000), to detect Ty1-tagged RON2, and subsequently stripped and reprobed for PfAMA1. Chemiluminescent signals were developed and visualized as described above and quantified using ImageJ.

To compare the relative retention of PfAMA1 following low-pH elution in lines 3600 and 3601, PfAMA1 signal intensities in each elution fraction were normalized to the corresponding Ty1-RON2 signal intensities. The AMA1 retention index was calculated as the ratio of normalized PfAMA1 signal intensity in the LDS elution fraction to that in the low-pH elution fraction.

AMA1 retention index = (PfAMA1/Ty1-RON2)LDS / (PfAMA1/Ty1-RON2) low pH

## Structural modeling and comparison of AMA1–RON2L complexes

Structural models of AMA1–RON2L complexes were generated using AlphaFold 3 (AF3; https://alphafoldserver.com/)(29). The input sequences were PfAMA1 residues 104–438 and PfRON2 residues 2026–2064 for the PfAMA1–PfRON2L complex, PbAMA1 residues 49–383 and PbRON2 residues 1913–1947 for the PbAMA1–PbRON2L complex, and PfAMA1 residues 25–438 and PbRON2 residues 1913–1947 for the PfAMA1–PbRON2L complex. AMA1 and RON2L were submitted as separate protein chains at a 1:1 stoichiometry using the default AF3 server settings. Five models from each submission were analyzed. Model confidence was assessed using pTM, ipTM and RON2L pLDDT scores.

The AF3-predicted structures were downloaded in mmCIF format and processed using Biopython(34). The sequence of each chain was mapped to the corresponding full-length AMA1 or RON2 sequence, and residues were renumbered and verified against the reference sequences. To assess the agreement between the predicted and experimentally determined structures, the five AF3 models of the PfAMA1–PfRON2L complex were superimposed on the crystal structure (PDB: 3ZWZ) using corresponding AMA1 Cα atoms. Cα root mean square deviations (RMSDs) for AMA1 and RON2L were calculated following superposition of AMA1. Intermolecular contacts were defined as residue pairs with a minimum distance of ≤4 Å between non-hydrogen atoms. Recovery of crystal structure contacts was calculated using residues present in both structures.

The predicted PbAMA1–PbRON2L and PfAMA1–PbRON2L complexes were compared for buried interface area, intermolecular residue contacts, residue-specific surface burial and interatomic distances. Solvent-accessible surface areas (SASAs) were calculated using a custom Python implementation of the Shrake–Rupley algorithm(35), with a solvent probe radius of 1.4 Å and 960 surface points per atom. Buried surface area was calculated as the difference in SASA of each chain in isolation and in the complex at the same coordinates. Interface area was calculated as half the sum of the buried surface areas of the two chains. Side-chain burial was calculated excluding backbone atoms. Local interactions were examined by measuring distances between specified atoms or the minimum distance between non-hydrogen atoms of selected residue pairs.

Quantitative data are presented as mean ± SD of five predicted models per complex. Structural overlays and residue close-ups were generated using PyMOL (Schrödinger, LLC) following superposition of AMA1. Model 0 from each AF3 submission was used for visualization in Fig. 5, and the distances shown in the figure were measured in these structures.

## RNA sequencing and transcriptomic analysis of transgenic parasite lines

For comparative transcriptomic analysis of lines 3524, 3524_ADP_ and 3600, blood was collected from three independently infected mice per parasite line when parasitemia exceeded 3%. Blood-stage parasites were cultured *ex vivo* for 16 h at 37°C, and schizonts were enriched by Nycodenz density-gradient centrifugation. Approximately 10⁷ schizonts per sample were lysed using 0.05% saponin, and total RNA was extracted using TRIzol LS reagent (Life Technologies), followed by genomic DNA removal (Thermo Fisher Scientific; AM1906). Strand-specific RNA-seq libraries were prepared following poly(A) mRNA enrichment using the NEBNext Ultra Directional RNA Library Prep Kit (NEB; E7420S) and subjected to paired-end sequencing on an Illumina NovaSeq X Plus (Novogene, USA). Reads were quality-filtered using fastp(36) and aligned to the *P. berghei* ANKA reference genome (PlasmoDB v71) using HISAT2(37). Gene-level read counts were obtained using featureCounts(38) (v2.0.6).

Transcriptomic analyses were performed in R using Posit Cloud (https://posit.cloud/). Following exclusion of genes with low read counts (<10), differential gene expression analysis was performed using DESeq2(39), with genes having an FDR < 0.05 considered differentially expressed. Principal component analysis (PCA) was performed using the 500 most variable genes following variance-stabilizing transformation (VST). A curated set of 172 genes associated with merozoite structure, invasion and egress was grouped into six functional categories (Table S1). Enrichment of upregulated genes was assessed using a one-sided Fisher’s exact test against all genes with non-missing adjusted *P* values in each comparison, with Benjamini–Hochberg correction across the 18 enrichment tests per analytical model. Heatmaps were generated using hierarchically clustered log₂ fold changes. For selected genes, DESeq2-normalized counts were log₂-transformed (count + 1) and expressed relative to the mean of line 3524 on the log₂ scale.

To account for potential differences in gametocyte content among the schizont-enriched preparations, a sample-specific score was calculated by averaging the standardized VST expression values of 92 curated sexual-stage-associated marker genes (Table S2). Differential gene expression analysis was repeated using this score as a covariate in DESeq2. For PCA, VST expression values were adjusted for the sexual-stage-associated expression score using the removeBatchEffect function in limma(40), with parasite line included in the design matrix. Functional enrichment analysis was repeated as described above. Raw read counts, normalized read counts and sample metadata, differential gene expression results, and functional enrichment results are provided in Data set S1-S4, respectively.

## Immunization and evaluation of vaccine efficacy

Recombinant 3D7 PfAMA1 comprising domains I–III and PfRON2L peptide were prepared as previously described(4, 9, 23). The PfAMA1–PfRON2L complex was prepared by mixing recombinant PfAMA1 with PfRON2L peptide at 1:3 molar ratio.

Female BALB/c mice (n = 14) were immunized intramuscularly three times at three-week intervals with the PfAMA1–PfRON2L complex formulated in complete Freund’s adjuvant (CFA) for the primary immunization and incomplete Freund’s adjuvant (IFA) for the two booster immunizations. Blood samples were collected three weeks after each immunization, and PfAMA1-specific antibody titers were determined by ELISA.

Three weeks after the final immunization, vaccinated mice were challenged intravenously with 2,500 iRBCs of WT (n = 4), 3524ADP (n = 5) or 3600 (n = 5) parasites. Age-matched naïve mice challenged with the corresponding parasite lines served as controls. Parasitemia was monitored by microscopic examination of Giemsa-stained thin blood smears daily through day 8 post-challenge and on alternate days thereafter until parasitemia cleared or mice reached humane endpoint criteria. To compare parasite burden between naïve and vaccinated mice, AUC was calculated for individual mice through days 16, 30 and 18 for WT, 3524ADP and 3600 parasites, respectively, corresponding to the day on which the last naïve mouse in each challenge group succumbed to infection, reached a humane endpoint or cleared parasitemia.

## Statistical analysis

Statistical analyses were performed using GraphPad Prism (v10.6.1), except for transcriptomic analyses, which were performed in R as described above. Individual mice were considered the experimental units for parasite growth and vaccine efficacy studies. AUC values for naïve and vaccinated mice challenged with the same parasite line were compared using an unpaired *t*-test. Statistical tests, sample sizes and measures of variation for individual experiments are indicated in the corresponding figure legends. Differences were considered statistically significant at *P* < 0.05 unless otherwise indicated.

## Acknowledgements

P.S. and D.S were in part supported by the NIH (R01AI155598). This work was supported by the Johns Hopkins Malaria Research Institute and the Bloomberg Philanthropies.

---

**Fig. S1:**
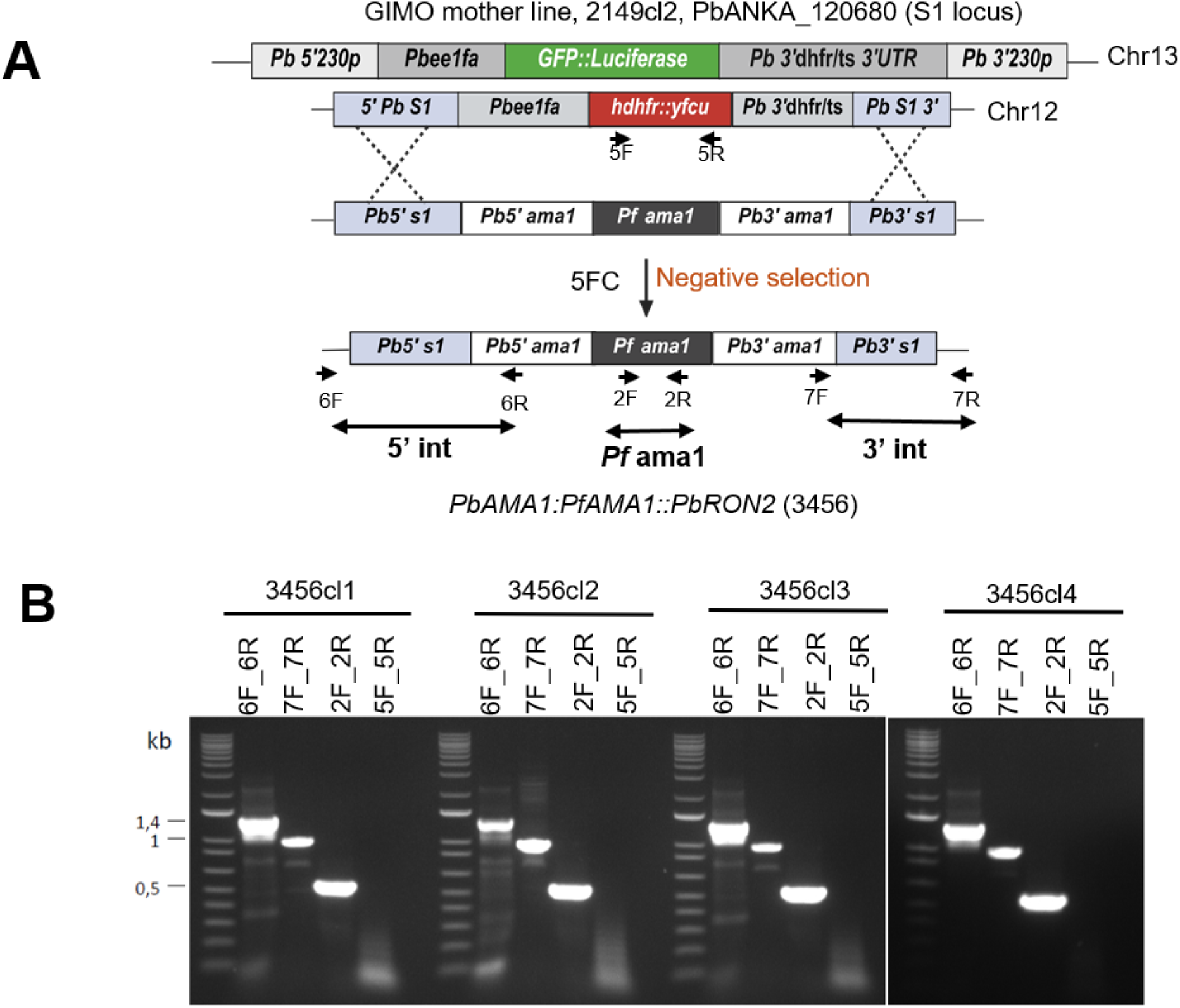
Generation of chimeric *P*. *berghei* lines expressing *P*. *falciparum* AMA1 in GIMO mother line 2149cl2. **(A)** Schematic illustrating the generation of transgenic *P. berghei* ANKA line 3456 expressing Pf*ama1*. Construct pL2401, encoding Pf*ama*1 (black), was integrated into the *s1* locus of the parental GIMO mother line 2149cl2 via double-crossover homologous recombination. Negative selection removed the *hdhfr::yfcu* selectable marker cassette, yielding line 3456. Black arrows indicate primer binding sites for diagnostic PCR. **(B)** Diagnostic PCR analysis of line 3456 clones confirming the intact WT *Pbama1* locus and *Pfama1* integration at the *s1* locus. Primer pairs 6F/6R and 7F/7R confirmed 5′ and 3′ integration, respectively, 2F/2R confirmed *Pfama1* insertion at *s1*, and 5F/5R detected the *hdhfr* selectable marker.

**Fig. S2:**
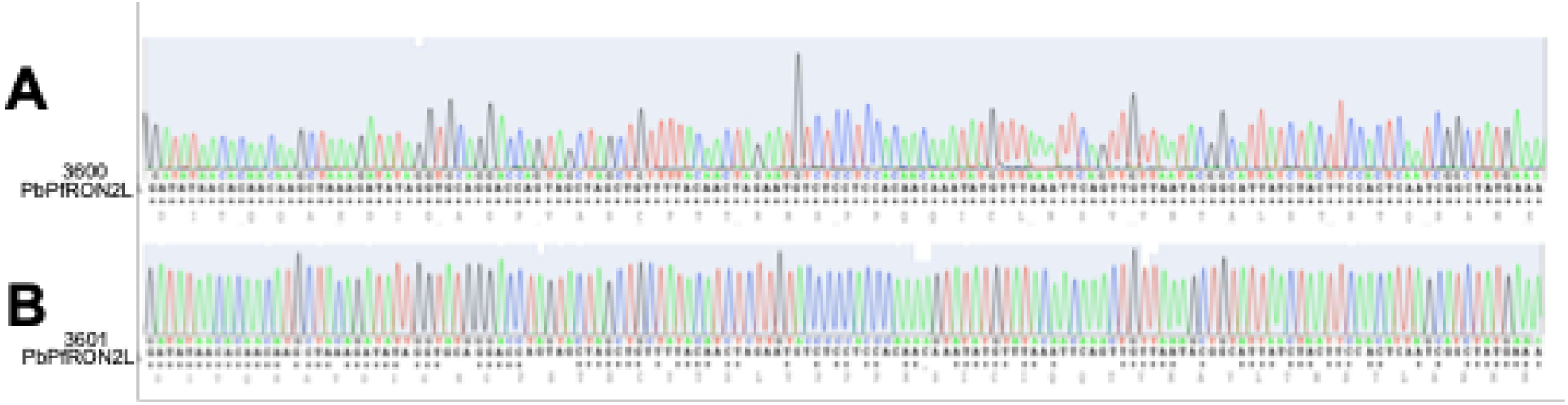
**Sequencing confirmation of 3600 and 3601**. **(A)** Sanger sequencing chromatogram of the modified *Pfron2L* locus in parasite line 3600, with colored peaks representing individual nucleotides. Below, the *Pfron2L* nucleotide sequence from line 3600 is aligned with the donor sequence from the transfection construct (pL2414), alongside the translated amino acid sequence. Asterisks (*) denote conserved nucleotides, whereas blanks indicate mismatches. **(B)** Sequencing chromatogram of the modified *Pbron2L* locus in line 3601. Below, the sequence is aligned with *Pfron*2L locus from pL2414 to highlight variations between *Pbron*2L and *Pfron*2l, including the translated reading frame. Asterisks (*) indicate identical nucleotides; blanks denote mismatches.

**Fig. S3:**
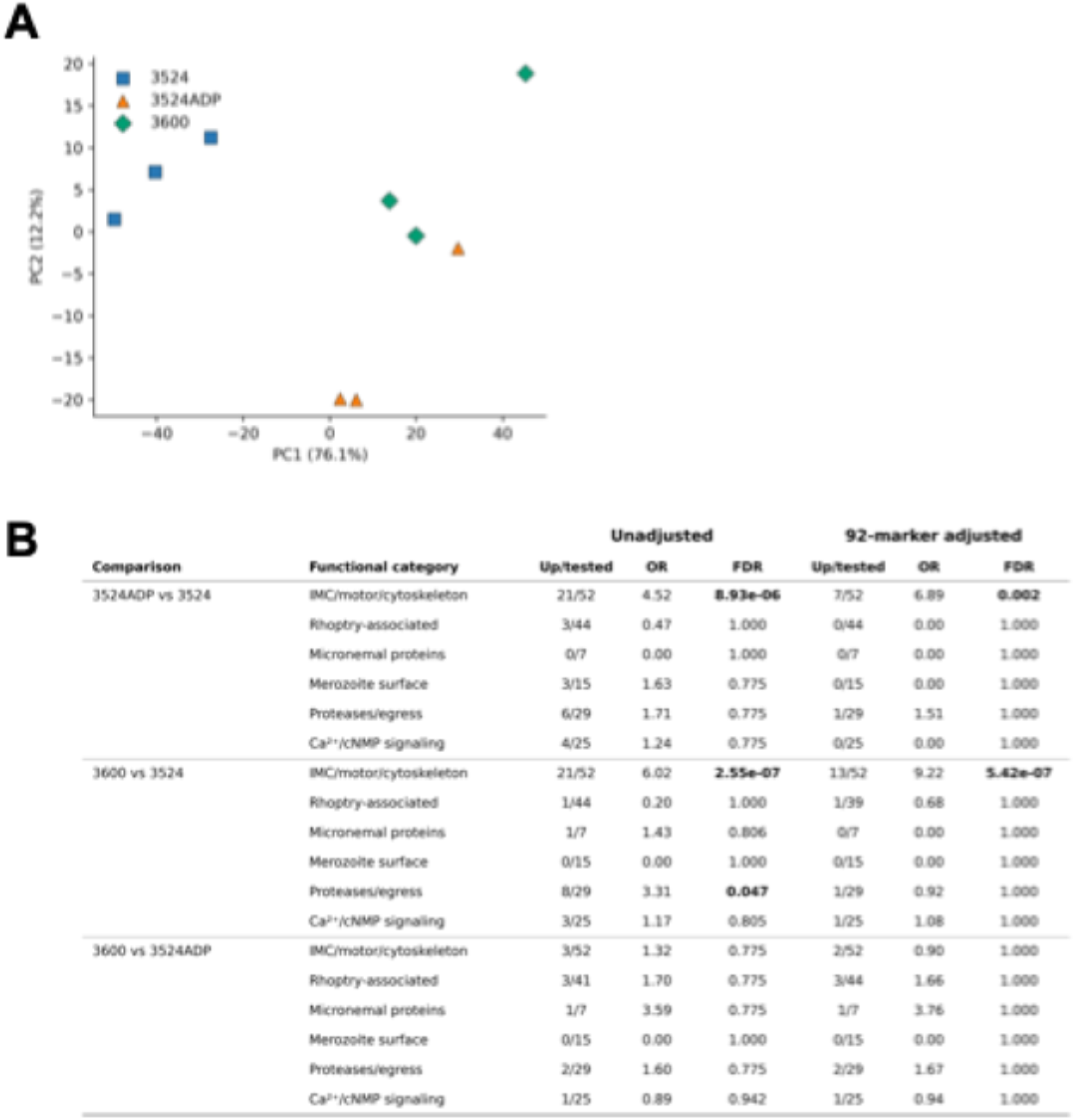
(A) Adjusted principal component analysis of RNA-seq profiles of schizont-enriched preparations of 3524, 3524_ADP_ and 3600 parasites (three biological replicates per line). **(B)** Comparison of functional enrichment of upregulated genes before and after adjustment. Enrichment was assessed using a one-sided Fisher’s exact test with Benjamini–Hochberg correction. OR, odds ratio; FDR, false discovery rate. Significant FDR values (< 0.05) are shown in bold.

## References

1. Alam N, Farrell B, Jamwal A, Higgins MK. 2026. Erythrocyte invasion in malaria: from molecular mechanisms to rational vaccines. Nat Rev Microbiol 24:97–110.

2. Cowman AF, Tonkin CJ, Tham W-H, Duraisingh MT. 2017. The Molecular Basis of Erythrocyte Invasion by Malaria Parasites. Cell Host Microbe 22:232–245.

3. Riglar DT, Richard D, Wilson DW, Boyle MJ, Dekiwadia C, Turnbull L, Angrisano F, Marapana DS, Rogers KL, Whitchurch CB, Beeson JG, Cowman AF, Ralph SA, Baum J. 2011. Super-resolution dissection of coordinated events during malaria parasite invasion of the human erythrocyte. Cell Host Microbe 9:9–20.

4. Srinivasan P, Beatty WL, Diouf A, Herrera R, Ambroggio X, Moch JK, Tyler JS, Narum DL, Pierce SK, Boothroyd JC, Haynes JD, Miller LH. 2011. Binding of Plasmodium merozoite proteins RON2 and AMA1 triggers commitment to invasion. Proc Natl Acad Sci U S A 108:13275–13280.

5. Lamarque M, Besteiro S, Papoin J, Roques M, Vulliez-Le Normand B, Morlon-Guyot J, Dubremetz J-F, Fauquenoy S, Tomavo S, Faber BW, Kocken CH, Thomas AW, Boulanger MJ, Bentley GA, Lebrun M. 2011. The RON2-AMA1 interaction is a critical step in moving junction-dependent invasion by apicomplexan parasites. PLoS Pathog 7:e1001276.

6. Tonkin ML, Roques M, Lamarque MH, Pugnière M, Douguet D, Crawford J, Lebrun M, Boulanger MJ. 2011. Host cell invasion by apicomplexan parasites: insights from the co-structure of AMA1 with a RON2 peptide. Science 333:463–467.

7. Cao J, Kaneko O, Thongkukiatkul A, Tachibana M, Otsuki H, Gao Q, Tsuboi T, Torii M. 2009. Rhoptry neck protein RON2 forms a complex with microneme protein AMA1 in Plasmodium falciparum merozoites. Parasitol Int 58:29–35.

8. Vulliez-Le Normand B, Tonkin ML, Lamarque MH, Langer S, Hoos S, Roques M, Saul FA, Faber BW, Bentley GA, Boulanger MJ, Lebrun M. 2012. Structural and functional insights into the malaria parasite moving junction complex. PLoS Pathog 8:e1002755.

9. Srinivasan P, Ekanem E, Diouf A, Tonkin ML, Miura K, Boulanger MJ, Long CA, Narum DL, Miller LH. 2014. Immunization with a functional protein complex required for erythrocyte invasion protects against lethal malaria. Proc Natl Acad Sci U S A 111:10311–10316.

10. Angage D, Chmielewski J, Maddumage JC, Hesping E, Caiazzo S, Lai KH, Yeoh LM, Menassa J, Opi DH, Cairns C, Puthalakath H, Beeson JG, Kvansakul M, Boddey JA, Wilson DW, Anders RF, Foley M. 2024. A broadly cross-reactive i-body to AMA1 potently inhibits blood and liver stages of Plasmodium parasites. Nat Commun 15:7206.

11. Drew DR, Wilson DW, Weiss GE, Yeoh LM, G Henshall I, Crabb BS, Dutta S, Gilson PR, Beeson JG. 2023. Defining species-specific and conserved interactions of apical membrane protein 1 during erythrocyte invasion in malaria to inform multi-species vaccines. Cell Mol Life Sci 80:74.

12. Drew DR, Wilson DW, Weiss GE, Yeoh LM, G Henshall I, Crabb BS, Dutta S, Gilson PR, Beeson JG. 2023. Defining species-specific and conserved interactions of apical membrane protein 1 during erythrocyte invasion in malaria to inform multi-species vaccines. Cell Mol Life Sci 80:74.

13. Triglia T, Healer J, Caruana SR, Hodder AN, Anders RF, Crabb BS, Cowman AF. 2000. Apical membrane antigen 1 plays a central role in erythrocyte invasion by Plasmodium species. Mol Microbiol 38:706–718.

14. Drew DR, Sanders PR, Weiss G, Gilson PR, Crabb BS, Beeson JG. 2018. Functional Conservation of the AMA1 Host-Cell Invasion Ligand Between P. falciparum and P. vivax: A Novel Platform to Accelerate Vaccine and Drug Development. J Infect Dis 217:498–507.

15. Lee S-K, Low LM, Andersen JF, Yeoh LM, Valenzuela Leon PC, Drew DR, Doehl JSP, Calvo E, Miller LH, Beeson JG, Gunalan K. 2023. The direct binding of Plasmodium vivax AMA1 to erythrocytes defines a RON2-independent invasion pathway. Proc Natl Acad Sci U S A 120:e2215003120.

16. Healer J, Triglia T, Hodder AN, Gemmill AW, Cowman AF. 2005. Functional analysis of Plasmodium falciparum apical membrane antigen 1 utilizing interspecies domains. Infect Immun 73:2444–2451.

17. Ouattara A, Takala-Harrison S, Thera MA, Coulibaly D, Niangaly A, Saye R, Tolo Y, Dutta S, Heppner DG, Soisson L, Diggs CL, Vekemans J, Cohen J, Blackwelder WC, Dube T, Laurens MB, Doumbo OK, Plowe CV. 2013. Molecular basis of allele-specific efficacy of a blood-stage malaria vaccine: vaccine development implications. J Infect Dis 207:511–519.

18. Drew DR, Hodder AN, Wilson DW, Foley M, Mueller I, Siba PM, Dent AE, Cowman AF, Beeson JG. 2012. Defining the antigenic diversity of Plasmodium falciparum apical membrane antigen 1 and the requirements for a multi-allele vaccine against malaria. PLoS One 7:e51023.

19. Bailey JA, Berry AA, Travassos MA, Ouattara A, Boudova S, Dotsey EY, Pike A, Jacob CG, Adams M, Tan JC, Bannen RM, Patel JJ, Pablo J, Nakajima R, Jasinskas A, Dutta S, Takala-Harrison S, Lyke KE, Laurens MB, Niangaly A, Coulibaly D, Kouriba B, Doumbo OK, Thera MA, Felgner PL, Plowe CV. 2020. Microarray analyses reveal strain-specific antibody responses to Plasmodium falciparum apical membrane antigen 1 variants following natural infection and vaccination. Sci Rep 10:3952.

20. Takala SL, Coulibaly D, Thera MA, Batchelor AH, Cummings MP, Escalante AA, Ouattara A, Traoré K, Niangaly A, Djimdé AA, Doumbo OK, Plowe CV. 2009. Extreme polymorphism in a vaccine antigen and risk of clinical malaria: implications for vaccine development. Sci Transl Med 1:2ra5.

21. Anders RF, Crewther PE, Edwards S, Margetts M, Matthew ML, Pollock B, Pye D. 1998. Immunisation with recombinant AMA-1 protects mice against infection with Plasmodium chabaudi. Vaccine 16:240–247.

22. Crewther PE, Matthew ML, Flegg RH, Anders RF. 1996. Protective immune responses to apical membrane antigen 1 of Plasmodium chabaudi involve recognition of strain-specific epitopes. Infect Immun 64:3310–3317.

23. Srinivasan P, Baldeviano GC, Miura K, Diouf A, Ventocilla JA, Leiva KP, Lugo-Roman L, Lucas C, Orr-Gonzalez S, Zhu D, Villasante E, Soisson L, Narum DL, Pierce SK, Long CA, Diggs C, Duffy PE, Lescano AG, Miller LH. 2017. A malaria vaccine protects Aotus monkeys against virulent Plasmodium falciparum infection. NPJ Vaccines 2:14.

24. Yanik S, Venkatesh V, Parker ML, Ramaswamy R, Diouf A, Sarkar D, Miura K, Long CA, Boulanger MJ, Srinivasan P. 2023. Structure guided mimicry of an essential P. falciparum receptor-ligand complex enhances cross neutralizing antibodies. Nat Commun 14:5879.

25. Patel PN, Dickey TH, Diouf A, Salinas ND, McAleese H, Ouahes T, Long CA, Miura K, Lambert LE, Tolia NH. 2023. Structure-based design of a strain transcending AMA1-RON2L malaria vaccine. Nat Commun 14:5345.

26. Lacroix C, Giovannini D, Combe A, Bargieri DY, Späth S, Panchal D, Tawk L, Thiberge S, Carvalho TG, Barale J-C, Bhanot P, Ménard R. 2011. FLP/FRT-mediated conditional mutagenesis in pre-erythrocytic stages of Plasmodium berghei. Nat Protoc 6:1412–1428.

27. Fernandes P, Loubens M, Le Borgne R, Marinach C, Ardin B, Briquet S, Vincensini L, Hamada S, Hoareau-Coudert B, Verbavatz J-M, Weiner A, Silvie O. 2022. The AMA1-RON complex drives Plasmodium sporozoite invasion in the mosquito and mammalian hosts. PLoS Pathog 18:e1010643.

28. Kolli SK, Salman AM, Ramesar J, Chevalley-Maurel S, Kroeze H, Geurten FGA, Miyazaki S, Mukhopadhyay E, Marin-Mogollon C, Franke-Fayard B, Hill AVS, Janse CJ. 2021. Screening of viral-vectored P. falciparum pre-erythrocytic candidate vaccine antigens using chimeric rodent parasites. PLoS One 16:e0254498.

29. Abramson J, Adler J, Dunger J, Evans R, Green T, Pritzel A, Ronneberger O, Willmore L, Ballard AJ, Bambrick J, Bodenstein SW, Evans DA, Hung C-C, O’Neill M, Reiman D, Tunyasuvunakool K, Wu Z, Žemgulytė A, Arvaniti E, Beattie C, Bertolli O, Bridgland A, Cherepanov A, Congreve M, Cowen-Rivers AI, Cowie A, Figurnov M, Fuchs FB, Gladman H, Jain R, Khan YA, Low CMR, Perlin K, Potapenko A, Savy P, Singh S, Stecula A, Thillaisundaram A, Tong C, Yakneen S, Zhong ED, Zielinski M, Žídek A, Bapst V, Kohli P, Jaderberg M, Hassabis D, Jumper JM. 2024. Accurate structure prediction of biomolecular interactions with AlphaFold 3. Nature 630:493–500.

30. Olivieri A, Collins CR, Hackett F, Withers-Martinez C, Marshall J, Flynn HR, Skehel JM, Blackman MJ. 2011. Juxtamembrane shedding of Plasmodium falciparum AMA1 is sequence independent and essential, and helps evade invasion-inhibitory antibodies. PLoS Pathog 7:e1002448.

31. Howell SA, Hackett F, Jongco AM, Withers-Martinez C, Kim K, Carruthers VB, Blackman MJ. 2005. Distinct mechanisms govern proteolytic shedding of a key invasion protein in apicomplexan pathogens. Mol Microbiol 57:1342–1356.

32. Braks JAM, Franke-Fayard B, Kroeze H, Janse CJ, Waters AP. 2006. Development and application of a positive-negative selectable marker system for use in reverse genetics in Plasmodium. Nucleic Acids Res 34:e39.

33. Janse CJ, Ramesar J, Waters AP. 2006. High-efficiency transfection and drug selection of genetically transformed blood stages of the rodent malaria parasite Plasmodium berghei. Nat Protoc 1:346–356.

34. Cock PJA, Antao T, Chang JT, Chapman BA, Cox CJ, Dalke A, Friedberg I, Hamelryck T, Kauff F, Wilczynski B, de Hoon MJL. 2009. Biopython: freely available Python tools for computational molecular biology and bioinformatics. Bioinformatics 25:1422–1423.

35. Shrake A, Rupley JA. 1973. Environment and exposure to solvent of protein atoms. Lysozyme and insulin. J Mol Biol 79:351–371.

36. Chen S, Zhou Y, Chen Y, Gu J. 2018. fastp: an ultra-fast all-in-one FASTQ preprocessor. Bioinformatics 34:i884–i890.

37. Kim D, Paggi JM, Park C, Bennett C, Salzberg SL. 2019. Graph-based genome alignment and genotyping with HISAT2 and HISAT-genotype. Nat Biotechnol 37:907–915.

38. Liao Y, Smyth GK, Shi W. 2014. featureCounts: an efficient general purpose program for assigning sequence reads to genomic features. Bioinformatics 30:923–930.

39. Love MI, Huber W, Anders S. 2014. Moderated estimation of fold change and dispersion for RNA-seq data with DESeq2. Genome Biol 15:550.

40. Ritchie ME, Phipson B, Wu D, Hu Y, Law CW, Shi W, Smyth GK. 2015. limma powers differential expression analyses for RNA-sequencing and microarray studies. Nucleic Acids Res 43:e47.

